# SMKA: profiling cross-taxa locomotor transitions by threshold-free segmentation and human-adjudicated state modeling

**DOI:** 10.64898/2026.12.13.773700

**Authors:** Danylo Sokolov, Oleg Mayorov, Anatoly Bozhkov

## Abstract

**Background:** Conventional open-field test (OFT) analysis frequently reduces locomotor activity to session-level summaries or prespecified movement thresholds, whereas higher-dimensional behavioral approaches may require anatomical keypoints, trained pose-estimation models and more elaborate computational representations. Thus, an approach that preserves rich temporal and multivariate kinematic structure from centroid trajectories is actively sought.

**New method:** We developed the system for motor kinematics assessment (SMKA), a centroid-based, human-adjudicated framework combining dual-resolution energy-statistic changepoint detection, variance-filtered segment fusion, three-component Gaussian mixture classification of kinematic features, and video-synchronized adjudication of kinematic states, with T-subtyping and state transition analysis.

**Results:** SMKA was demonstrated on five single-subject recordings representing rat, mouse, carpenter ant, fruit fly and zebrafish at various frames per second (fps), covering rectangular and circular arenas and a two-dimensional (2D) representation of an aquarium, with segmentation and classification sensitivity, feature ablation, random-seed robustness, reproducibility, agreement with the reference adjudication.

**Comparison with existing methods:** We offer an alternative to conventional frame-wise velocity-threshold classification, providing an integrated and adaptable framework for temporally resolved, multivariate profiling of locomotor states, transitions and exploratory subtypes across diverse recording configurations.

**Conclusion:** SMKA makes comprehensive, temporally resolved locomotor analysis more accessible to non-specialists, offering an efficient and reproducible approach to behavioral profiling across diverse experimental settings while retaining the analytical economy of centroid-based tracking.

**Highlights:**

− Compact 2D centroid trajectory profiling
− Dual-resolution changepoint segmentation with variance-filtered merging
− Threshold-free Gaussian mixture classification and Lidstone-smoothed transition scoring
− Human-in-the-loop video adjudication feeding exploratory subtyping and transition matrices
− Cross-species workflow demonstration across five taxa and diverse 2D arena geometries

**Graphical abstract:** 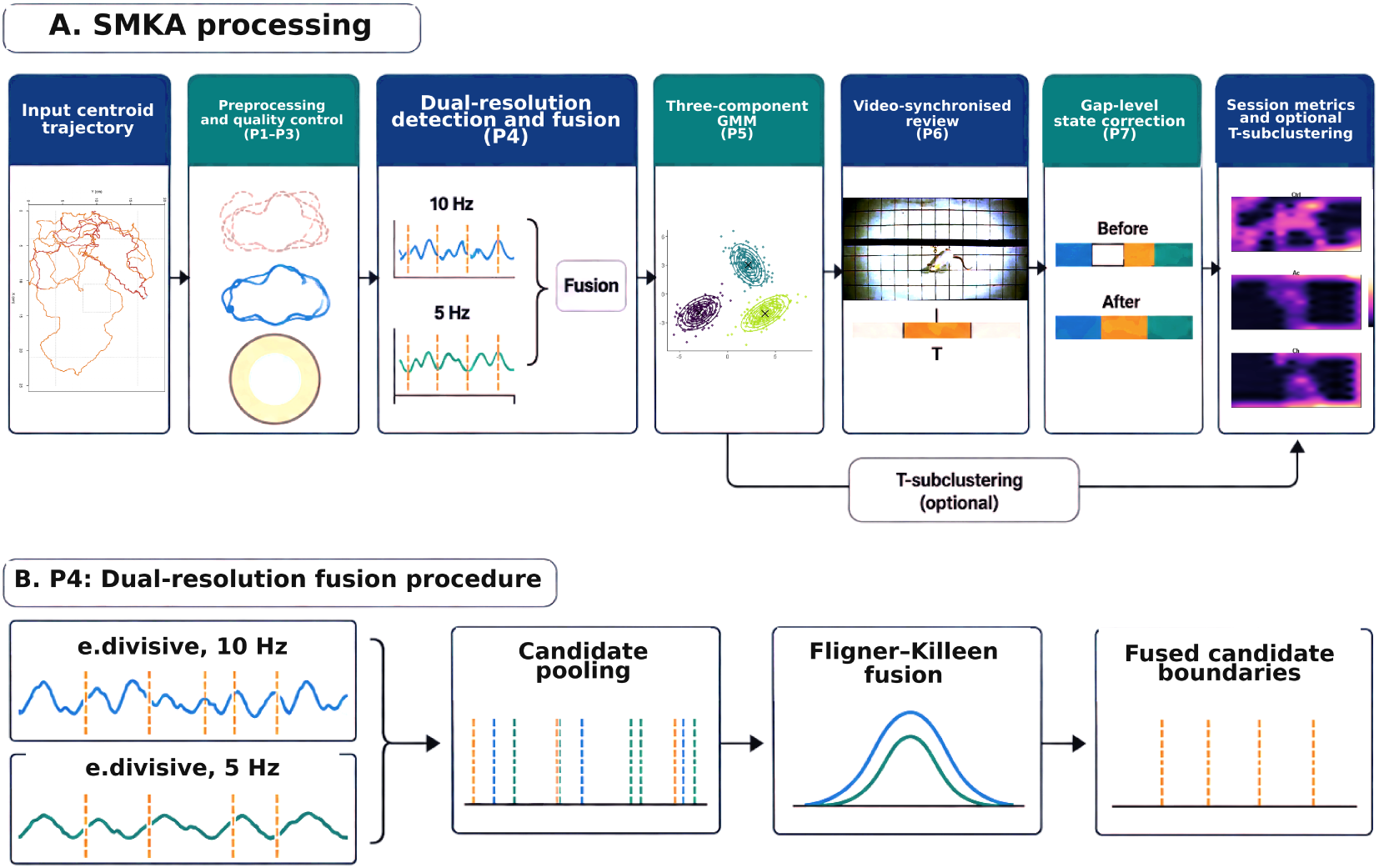

## 1. Introduction

Quantitative open-field test (OFT) analysis remains a cornerstone of preclinical behavioral phenotyping, widely used to characterize treatment-induced, habituation-related and anxiety-associated behavioral variation (Denenberg, 1969; Crowne, 1987). The interpretive value of OFT measurements depends on how continuous movement is segmented and represented: the segmentation scale determines whether global or short-term structure is captured, segmentation procedures require comparison with a reference, and the choice of analysis window alters behavioral summaries (Blau 2024, Potts 2018 and Truong 2017). Conventional analyses frequently reduce complex activity sequences to session-level summaries – total distance, mean velocity or bout counts – which can obscure temporal organisation and transitions between movement patterns (Gurarie, 2009; Gómez-Marín et al., 2014; Sethi, 2025). Rule-based approaches preserve some temporal structure through predefined displacement or velocity thresholds, including fixed-length and changepoint segmentation, but may represent inadequately episodes defined by the joint temporal organization of several kinematic variables (Gurarie et al., 2009; Sethi et al., 2025).

Recent computational approaches increasingly derive higher-dimensional behavioral representations from acquired trajectories (Bialek, 2022; Fayat, 2025). Deep-learning pose-estimation frameworks infer movement from anatomically defined keypoints and require training data and model representations adapted to the target species and context (Pereira et al., 2022; Blau, 2024). Unsupervised discovery approaches, including AR-HMM/MoSeq and keypoint-based extensions, identify recurring movement patterns without predefined labels and can resolve fine-scale behavioral structure, but the ethological interpretation of discovered motifs requires subsequent validation (Berman, 2018; Brown and De Bivort, 2018; Nater et al., 2010; Wiltschko et al., 2015; Lin, 2023; Weinreb et al., 2023). Centroid-based representations have lower input requirements and avoid dependence on pose estimation, at the cost of postural and body-part-level information (Wiltschko et al., 2015; Datta, 2019; Wilson, 2019; Pereira et al., 2022; Lin, 2023). Compact, interpretable by non-specialists and reproducible lower dimensional approaches therefore remain relevant where maximal dimensionality is not the objective (Datta et al., 2019b; Blau et al., 2024). Here we introduce the system for motor kinematics assessment, SMKA, a method for trajectory-based behavioral analysis in arena-based assays that derives compact kinematic representations of movement organization from two-dimensional, 2D, centroid trajectories.

The contribution is methodological: a parameter-constrained, operator-adjudicated pipeline that converts centroid coordinates into state sequences and transition statistics. SMKA constrains the primary representation to three kinematically defined operational state labels – freezing, F, a transitional kinematic state, T, and locomotion, L – intended for movement profiling and not as an exhaustive ethogram. Confirmed T-episodes are subsequently partitioned into exploratory kinematic subtypes. The framework comprises coordinate-level artifact rejection and dual-resolution temporal segmentation. In the segmentation stage, energy-statistic divisive bisection (e.divisive; Matteson and James, 2014) runs independently at nominal target sampling rates, f, of 5 and 10 Hz. The pooled candidate changepoints are fused by greedy bottom-up merging, in which candidates are ranked by permutation-based energy distance (Székely and Rizzo, 2004) and retained according to a Fligner-Killeen test of angular-velocity variance (Fligner and Killeen, 1976). The resulting segments are classified into the three states by a Gaussian mixture model (GMM; Fraley and Raftery, 2002; Scrucca, 2016) fitted to five segment-level kinematic features – mean velocity, angular-velocity variability, displacement rate, log-transformed segment duration and zero-velocity proportion. Transition structure is summarized using a Lidstone-smoothed coefficient, Sp, the smoothed proportion of T-originating transitions directed towards freezing (T→F) among all observed outgoing T transitions (T→F + T→L) (Lidstone, 1920). Sp is a transition-count-derived descriptor whose reliability depends on the number of observed T-originating transitions. Sp is not interpreted here as a validated measure of behavioral suppression, and its biological interpretation requires independent evaluation against behavioral measures in adequate setting.

An interactive human-in-the-loop (HIL) module enables video-based inspection of T-classified episodes before subtype assignment and construction of subtype-resolved transition matrices, allowing operator-mediated adjudication of classification conflicts and artifact-affected episodes. Subtype and transition analyses are gated on completion of this stage. We describe the pipeline and apply it to single-subject trajectories from five taxa (rat, mouse, carpenter ant, fruitfly, zebrafish) recorded at 25 and 60 frames per second, fps, in rectangular arenas of differing size and aspect ratio, non-standardized circular arena and aquarium treated as 2D (omitting the z-axis; Table 1). Outputs are characterised by tracking quality, segmentation and classification, agreement of two raters with a reference adjudication, agreement of a velocity-threshold baseline and of the unadjudicated classifier output with that reference, and sensitivity of segmentation and classification to permutation count, resolution architecture, feature scaling and random seed (Table 4). Manual scoring cannot supply an independent reference for this kind of profiling: without a threshold-free criterion, locomotion is indistinguishable from the transitional state T by eye, and the states are defined by kinematic features and not by a preexisting behavioral label. As in motif-discovery approaches such as MoSeq, behavioral categories are assigned after the fact (Wiltschko et al., 2015); in SMKA three states are preassigned by the classifier and confirmed or corrected in adjudication. Once exported, the adjudicated state vector of one rater (D.S.) therefore serves as the reference (ground-truth) adjudication against which the decisions of two further raters, the unadjudicated classifier output and a velocity-threshold baseline are scored. The study demonstrates the method. It does not establish the biological validity of the F/T/L states, T-subtypes or Sp. Data availability is described in Section 2.16.

## 2. Materials and methods

### 2.1. Subjects, recordings and ethics

Five single-animal trajectory datasets representing five taxa were selected to assess applicability across species and recording configurations (Table 1): *Camponotus* sp. (wild-caught female worker; Berman et al., 2014), *D. melanogaster* (wild type; Overman et al., 2024), *D. rerio* (fluoxetine-treated; Kalueff et al., 2013), *M. musculus* (male, freely moving; Zheng et al., 2026) and *R. norvegicus* (male Wistar, acute emotional stress; Bozhkov et al., 2017). Each taxon was represented by one session, so no between-subject or group-level inference was made. Sex was taken from the source publications and was not an analytical variable. Husbandry and experimental procedures are described in the original publications. The study was a secondary analysis of published, openly accessible recordings; no animals were recruited or manipulated, and no additional ethics approval was required.

**Table 1.** Recording and configuration parameters for the five-taxon feasibility corpus.

| **Subject (ID)** | **fps** | **Arena shape** | **Arena dimensions (cm; 1920 × 1080 px)** | **Frames (duration, s)** | **Center zone (cm)** | **Bin / periphery width (cm)** | **Source** |
|---|---|---|---|---|---|---|---|
| *Camponotus* sp. (1) | 25 | Rectangular | 25 × 20 | 5,989 (239.6) | 4 × 4 | 4 | Berman et al., 2014 |
| *D.rerio* (2) | 25 | Rectangular | 24 × 10,9 | 6,235 (249.4) | Disabled | 2 | Kalueff et al., 2013 |
| *M.musculus* (3) | 25 | Rectangular | 40 × 30 | 7,515 (300.6) | 5 × 5 | 5 | Zheng et al., 2026 |
| *R.norvegicus* (4) | 25 | Rectangular | 140 × 70 | 9,000 (360.0) | 40 × 30 | 10 | Bozhkov et al., 2017 |
| *D.melanogaster* (5) | 60 | Circular | Ø 7 cm (1080 px) | 19,999 (333.3) | Ø 2 | 1 | Overman et al., 2024 |

Abbreviations: fps, frames per second.

For rectangular arenas, coordinates were mapped to a 1920 × 1080 pixel, px, reference frame. Owing to differences in arena aspect ratios, horizontal and vertical pixel-to-distance coefficients were determined separately (rat: 13.7 and 15.4 px/cm, respectively) and per-axis scaling was applied (Section 2.2). The periphery was defined as a band one spatial bin wide along the designated walls of rectangular arenas (zebrafish: bottom wall) and as a ring of equivalent width in the circular arena.

All sessions were processed with the dual-stage pipeline in its automatic fusion mode, permutation count R = 23 (precision margin ±0.09; Section 2.7.2), random seed 42 and T-subtype stability bootstrap B = 1,000. Each session was adjudicated independently by three raters (15 adjudicated runs). All raters were authors and developers of the system. The adjudicated P7 state vector of rater D.S., confirmed against the synchronized session video, is the reference adjudication of the session; the decisions of O.M. and A.B. are scored against it (Section 2.15). No written adjudication instructions were provided, and raters were blind to each other’s decisions and reviewed identical classifier output.

### 2.2. Trajectory acquisition and input format

Sessions were recorded using fixed cameras positioned either overhead (top view: rat, mouse, carpenter ant, fruit fly) or laterally (side view: zebrafish). Animal trajectories were extracted by one author (DS) with UMATracker (Yamanaka et al., 2018) using the K-means with tracking algorithm (one tracked object, frame delta = 1, distance threshold = 50; software defaults). The only SMKA input is a CSV file with per-frame whole-body centroid coordinates in pixels. The system operates downstream of tracking and is software-independent of the tracking algorithm used, but the resulting classification depends on the tracking quality, which is assessed only for coordinate artefacts in Section 2.4.

Arena dimensions (px and cm), fps and zone geometry were entered at import ( Table 1). Pixel-to-centimetre conversion used independent linear scaling coefficients for the horizontal and vertical axes; for the circular arena the pixel diameter was applied to both axes, and coordinates were re-centred on the entered arena centre. All kinematic and spatial computations were done in centimetres with Δt = 1/fps. Zone membership was assigned per frame from the smoothed centroid. Zones were used only for post hoc spatial analysis and not for segmentation or classification.

For the circular arena, occupancy used a polar layout with a central disc, an intermediate ring and a peripheral ring one spatial bin. The two rings were each divided into 22 equal sectors (16.36°), yielding 45 cells for the Ø 7 cm arena (Ø 2 cm centre, 1 cm periphery). Occupancy was determined by point-in-polygon tests. Normalised spatial entropy was determined by dividing Shannon entropy by log_2_(N), where N is the number of cells (or grid bins) included.

### 2.3. Software and implementation

SMKA was implemented in R 4.3.2/Shiny with shiny 1.10.0, shinyjs 2.1.0, DT 0.34.0, ecp 3.1.6 (Matteson and James, 2014; unmodified), mclust 6.1.1 (Fraley and Raftery, 2002), zoo 1.8.13, dplyr 1.1.4, processx 3.8.6, MBA 0.1.2, fields 16.3.1, and viridisLite 0.4.2. Video frames for adjudication were extracted with FFmpeg (2026-08-27-git-a6f573a1db, essentials build; www.gyan.dev) as JPEG images (≤640 px width, one per frame); playback fps was read from video metadata. Computations ran on an AMD A6-3410MX APU with 10 GB RAM (with minimum 8 GB recommended) under Microsoft Windows 10.

The pipeline has seven sequential stages (P1-P7) and an optional T-subcluster module ( Table 2). Fixed parameters are provided in Table 3.

**Table 2.** SMKA stages and principal outputs.

| **Stage** | **Function** | **Principal output** |
|---|---|---|
| P1 | Coordinate artefact screening | Cleaned trajectory; quality grade |
| P2 | Smoothing; kinematic feature extraction | Velocity, heading, angular velocity (raw and log-transformed) |
| P3 | Spatial zone assignment (post hoc analyse only) | Centre/periphery indicators |
| P4 | Dual-resolution changepoint detection; segment fusion | Fused segment table |
| P5 | Three-component GMM classification | Frame-wise F/T/L state vector |
| P6 | Video-synchronised review of T episodes | Retain/exclude decisions; reclassification targets; context overrides; gap decisions |
| P7 | Gap-level state correction | Adjudicated state vector; session-level metrics |
| T-subtyping (optional) | Kinematic subtyping of confirmed T segments | T1...Tk labels; extended transition matrix; stability and robustness metrics |

Abbreviations: GMM, Gaussian mixture model; F, freezing; T, transitional kinematic state; L, locomotion.

**Table 3.**
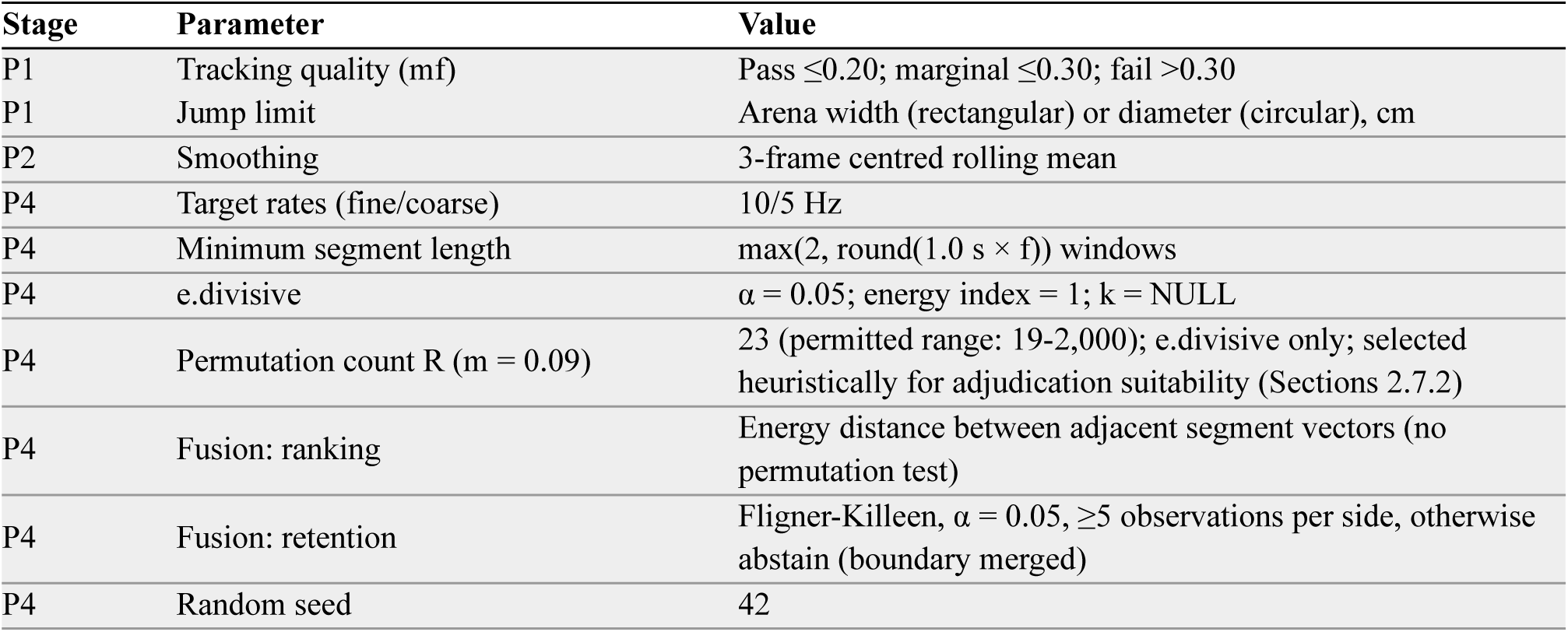
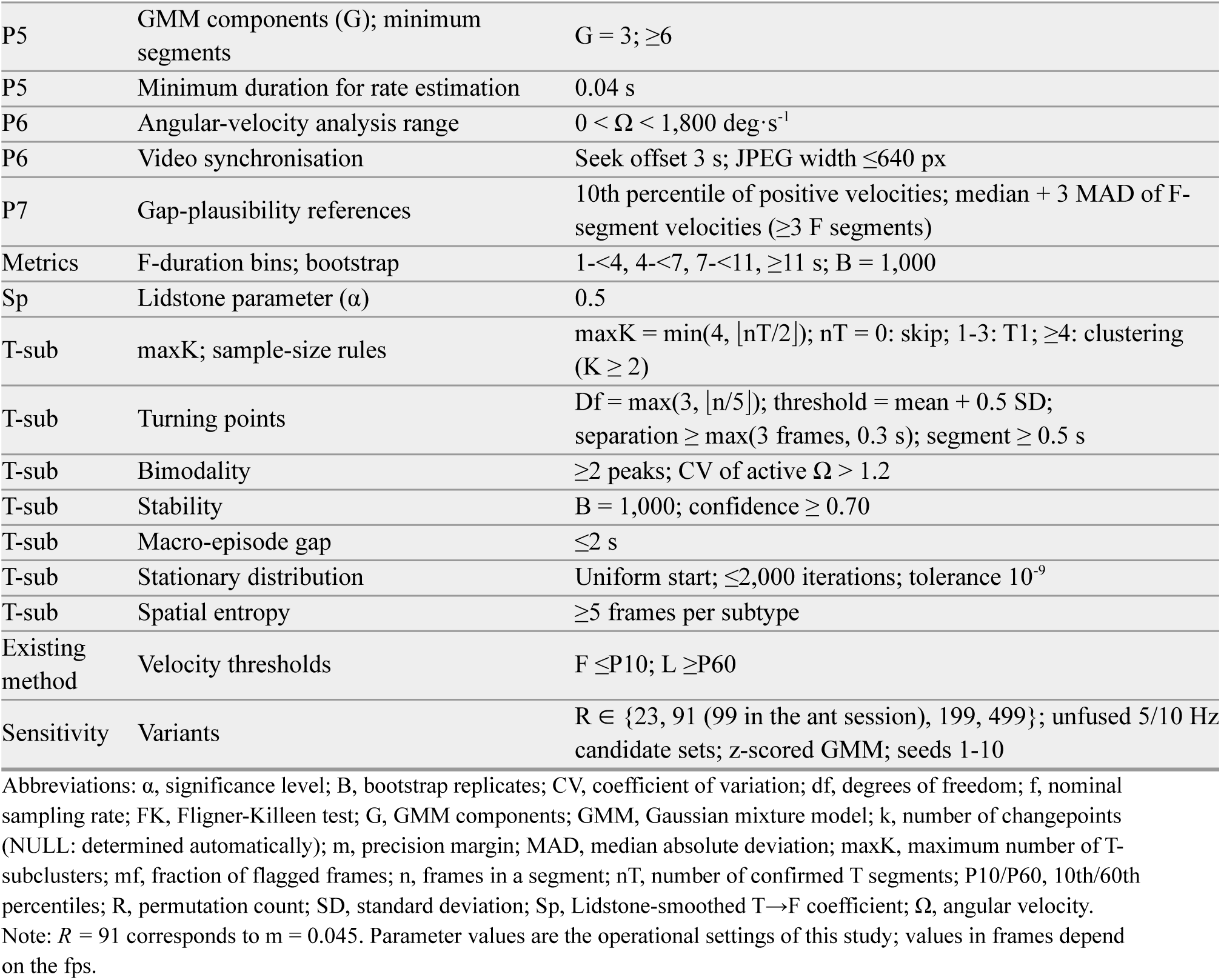
Parameter set.

| **Stage** | **Parameter** | **Value** |
|---|---|---|
| P1 | Tracking quality (mf) | Pass ≤0.20; marginal ≤0.30; fail >0.30 |
| P1 | Jump limit | Arena width (rectangular) or diameter (circular), cm |
| P2 | Smoothing | 3-frame centred rolling mean |
| P4 | Target rates (fine/coarse) | 10/5 Hz |
| P4 | Minimum segment length | max(2, round(1.0 s × f)) windows |
| P4 | e.divisive | α = 0.05; energy index = 1; k = NULL |
| P4 | Permutation count R (m = 0.09) | 23 (permitted range: 19-2,000); e.divisive only; selected heuristically for adjudication suitability (Sections 2.7.2) |
| P4 | Fusion: ranking | Energy distance between adjacent segment vectors (no permutation test) |
| P4 | Fusion: retention | Fligner-Killeen, α = 0.05, ≥5 observations per side, otherwise abstain (boundary merged) |
| P4 | Random seed | 42 |
| P5 | GMM components (G); minimum segments | G = 3; ≥6 |
| P5 | Minimum duration for rate estimation | 0.04 s |
| P6 | Angular-velocity analysis range | 0 < Ω < 1,800 deg·s<sup>-1</sup> |
| P6 | Video synchronisation | Seek offset 3 s; JPEG width ≤640 px |
| P7 | Gap-plausibility references | 10th percentile of positive velocities; median + 3 MAD of F-segment velocities (≥3 F segments) |
| Metrics | F-duration bins; bootstrap | 1-<4, 4-<7, 7-<11, ≥11 s; B = 1,000 |
| Sp | Lidstone parameter (α) | 0.5 |
| T-sub | maxK; sample-size rules | maxK = min(4, ⌊nT/2⌋); nT = 0: skip; 1-3: T1; ≥4: clustering (K ≥ 2) |
| T-sub | Turning points | Df = max(3, ⌊n/5⌋); threshold = mean + 0.5 SD; separation ≥ max(3 frames, 0.3 s); segment ≥ 0.5 s |
| T-sub | Bimodality | ≥2 peaks; CV of active Ω > 1.2 |
| T-sub | Stability | B = 1,000; confidence ≥ 0.70 |
| T-sub | Macro-episode gap | ≤2 s |
| T-sub | Stationary distribution | Uniform start; ≤2,000 iterations; tolerance 10<sup>-9</sup> |
| T-sub | Spatial entropy | ≥5 frames per subtype |
| Existing method | Velocity thresholds | F ≤P10; L ≥P60 |
| Sensitivity | Variants | R ∈ {23, 91 (99 in the ant session), 199, 499}; unfused 5/10 Hz candidate sets; z-scored GMM; seeds 1-10 |

Abbreviations: α, significance level; B, bootstrap replicates; CV, coefficient of variation; df, degrees of freedom; f, nominal sampling rate; FK, Fligner-Killeen test; G, GMM components; GMM, Gaussian mixture model; k, number of changepoints (NULL: determined automatically); m, precision margin; MAD, median absolute deviation; maxK, maximum number of T-subclusters; mf, fraction of flagged frames; n, frames in a segment; nT, number of confirmed T segments; P10/P60, 10th/60th percentiles; R, permutation count; SD, standard deviation; Sp, Lidstone-smoothed T→F coefficient; Ω, angular velocity.
Note: *R* = 91 corresponds to m = 0.045. Parameter values are the operational settings of this study; values in frames depend on the fps.

### 2.4. Coordinate quality control

Per-frame pixel coordinates were screened for (i) non-finite values, (ii) coordinates outside the arena (circular arena: 2% radial tolerance) and (iii) abrupt displacements (“jumps”), i.e. frame-to-frame distances exceeding the arena width (rectangular) or diameter (circular). The frame following a jump was also flagged. Flagged coordinates were set to missing on both axes, without interpolation or imputation. Tracking quality was graded from the proportion of flagged frames, mf: pass (≤0.2), marginal (0.2-0.3) or fail (>0.3; processing stops). The grade reflects detected coordinate artefacts only. It does not assess identity switches, drift or positional bias.

### 2.5. Trajectory smoothing and kinematic feature extraction

Each axis was smoothed independently with a centred three-frame rolling mean (NA-tolerant;120 ms at 25 fps, 50 ms at 60 fps). Flagged frames and edge frames without a complete window remained missing. From the smoothed trajectories determined were (i) frame-to-frame displacement (cm), (ii) velocity (displacement divided by Δt, cm⋅s^-1^); (iii) heading, atan^2^(Δy, Δx), unwrapped sequentially to remove discontinuities at ±π; (iv) absolute angular velocity, Ω (deg⋅s^-1^; magnitude of the heading derivative), and (v) log(1 + Ω), which compresses the right-skewed Ω distribution during feature construction.

### 2.6. Zone membership and missing values

Centre and periphery membership were determined per frame from the smoothed trajectory according to the predefined geometries. Spatial analyses excluded missing positions. For segmentation and classification, non-finite kinematic values corresponding to frames excluded during quality control (P1) were set to zero. Zero-variance channels were assigned constant zero values. This resulting observation matrix was used for descriptive and spatial analyses only and not supplied to either segmentation (P4) or classification (P5) stage. The flagged fraction, mf, is reported for every session (Section 3.1)

### 2.7. Dual-resolution changepoint segmentation and fusion

#### 2.7.1. Candidate generation

Multivariate changepoints were detected using e.divisive (α = 0.05, energy index = 1, k = NULL; Matteson and James, 2014) independently at f = 10 Hz (fine) and 5 Hz (coarse). The trajectory was partitioned into non-overlapping windows of s = max(1, round(fps/f)) frames, and trailing frames not filling a window were excluded. Because s is an integer, the realised sampling rate depends on the frame rate. At 25 fps the fine and coarse windows are 2 and 5 frames (12.5 Hz, 0.08 s; 5 Hz, 0.20 s). At 60 fps they are 6 and 12 frames (10 Hz, 0.10 s; 5 Hz, 0.20 s).

Each window was described by (i) mean non-zero velocity, (ii) the standard deviation (SD) of log(1 + Ω), and (iii) displacement rate – path length divided by window duration. Missing values were median-imputed, and variables were z-scored before e.divisive call within session. The minimum segment length was max(2, round(1.0 s × f)) windows (10 fine, 5 coarse), i.e. 0.8 s (fine) and 1.0 s (coarse) at 25 fps and 1.0 s for both at 60 fps. A resolution was omitted if fewer than twice the minimum number of windows was available.

e.divisive returns the index k of the first window of each new segment. Boundaries were converted to frame coordinates as k × s, i.e. the last frame of window k. Relative to a window-start convention, boundaries are therefore displaced by one window (0.08-0.20 s at 25 fps; 0.10-0.20 s at 60 fps). The convention was applied uniformly and not corrected post hoc.

The nominal 10/5 Hz pairing was selected following a resolution sweep comprising 1, 5, 10, 15, 20, 25 and 30 Hz, in alternative fine/coarse combinations, performed on the rat recording (Table 1), using the Bayesian information criterion (BIC) gap, T-subtype silhouette, bootstrap assignment confidence and rank robustness.

#### 2.7.2. Permutation count

The number of permutations, *R,* determines the precision of the estimated permutation p-value within e.divisive. Its standard error (SE) was approximated as: SE(*R*) = sqrt[α(1 - α)/*R*]. The permutation count was defined as the smallest integer for which the 95% confidence half-width at p = α did not exceed a prespecified precision margin, m:

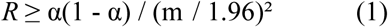

For m = 0.09, (1) gives 22.5, hence *R* = 23. Halving the margin (m = 0.045) gives 90.1, hence *R =* 91. The implementation restricts *R* to 19-2,000. The lower bound is the smallest *R* for which the minimum attainable p-value, 1/(R + 1), does not exceed α. The permutation p-value is (1 + *b*) / (*R* + 1), with *b* the number of permuted statistics at least as extreme as the observed one. With *R* = 23 the attainable values are 1/24 (0.042), 2/24 (0.083) etc., so e.divisive rejects only when the observed statistic exceeds all 23 permuted statistics. The cost of the permutation procedure in practice scales non-linearly with *R*. The seed (42) was set before each e.divisive run.

*R* = 23 was adopted as the heuristic operating value of SMKA’s automatic fusion mode. *R* is the only parameter of the segmentation stage that was examined against the operational criterion of adjudicability: a segment table is adjudicable when its segments are kinematically homogeneous enough that locomotor bouts can be assigned to a state during video review, and a lower permutation count lowers the computational load of the segmentation stage. Alternative counts were examined in the sensitivity analysis (Sections 2.14.4 and 3.4.1): *R* = 91 (*R* = 99 in the ant session; the two are interchangeable for this purpose), *R* = 199 (the smallest count of the range used by Matteson and James, 2014) and *R* = 499 (the count at which Matteson and James, 2014, report a plateau). *R* = 23 was retained for all sessions. It is not a statistically converged setting: with *R* = 23 the minimum attainable p-value is 1/24, and e.divisive accepts a boundary only when the observed statistic exceeds all 23 permuted statistics.

#### 2.7.3. Fusion

Changepoints from the two segmentation passes were pooled in frame coordinates and pruned to greedy bottom-up merging over a doubly linked list of boundaries. Each segment was represented by a three-dimensional feature vector – mean non-zero velocity, SD of log(1 + Ω), displacement rate, determined from unstandardised frame-wise measurements. Candidates were ranked by the energy distance between the vectors of the two adjacent segment (Székely and Rizzo, 2004) and evaluated in ascending order of distance, i.e. weakest first. For single vectors this distance equals twice their Euclidean distance in native units. It served only as a ranking criterion, and no permutation test was applied at the fusion stage.

Retention was decided by a Fligner-Killeen test (Fligner and Killeen, 1976) frame-wise Ω values on either side of the candidate boundary (missing values zero-filled; at least 5 observations per side, otherwise the test abstained). A boundary with p ≤ 0.05 was retained and excluded from further evaluation. Otherwise (including abstention) it was merged, and the ranking values of its two neighbours were recomputed. Retention therefore depends solely on heterogeneity of angular-velocity variance, and boundaries separating segments that differ mainly in velocity or displacement rate may be merged. Each evaluation (frame, energy distance, test statistic, p-value, action) was written to the analysis log. A diagnostic mode that adds an energy-distance permutation test and a brute-force check of the priority-queue implementation, and a single-resolution mode, are implemented but were not used for the reported analyses.

### 2.8. Kinematic classification

Each fused segment was described by variables: (i) mean non-zero velocity; (ii) SD of log(1 + Ω); (iii) displacement rate (total path length divided by max[duration, 0.04 s]; (iv) log(1 + duration); and (v) percentage of zero-velocity frames. Missing values were median-imputed within session.

Initial assignments followed a rule: F if velocity, SD of log(1 + Ω) and displacement rate were all at or below their session medians; L if velocity and displacement rate both exceeded their medians; T otherwise. When at least 6 segments were available, these were replaced by assignments from a three-component GMM fitted by expectation-maximisation (mclust; G = 3; covariance structure selected by BIC among mclust’s default parametrisation; Fraley and Raftery, 2002) on the unstandardised five-feature matrix. Components were ordered by their ascending mean velocity and assigned to operational labels: F (lowest), T (intermediate), L (highest), respectively, and neither was a validated behavioural state. The number of components (G = 3) was fixed a priori to impose the three-regime scheme, and BIC values for G = 2-5 were determined for diagnostic purposes only. With fewer than 6 segments, or if model fitting failed, the initial rule-based assignments were retained. The effect of z-scoring the features on the partition was assessed in the sensitivity analysis (Section 2.14.4).

Classification separation was summarized using a simplified silhouette index on z-scored velocity, SD of log(1 + Ω) and displacement rate) si = [b(i) - a(i)] / max[a(i), b(i)], where a(i) is the mean Euclidean distance from segment i to segments of its own class, and b(i) denotes the mean distance to all segments of the other classes. Since b(i) is not restricted to the nearest alternative class, the index differs from the conventional silhouette coefficient (Rousseeuw, 1987) and is not compared with conventional quality threshold. Standardisation was applied exclusively for silhouette calculation; the GMM was fitted to unstandardised features.

Segment-level assignments were expanded into a frame-wise state vector. Frames with undefined state assignments were set to F by default pending adjudication (Sections 2.9-2.10). No minimum state duration was imposed.

### 2.9. Review of transitional episodes

Contiguous T frames were extracted by run-length encoding. The review table listed, for each episode, onset and end frames and converted respective timestamps, episode duration, mean non-zero velocity, SD of Ω (0 < Ω < 1,800 deg·s^-1^), percentage of frames with velocity <1 cm·s^-1^, tortuosity (endpoint displacement divided by total path length) and the preceding and following states. All episodes were initially retained, with reclassification target and contextual state assignments inherited from classifier. For each episode the rater could (1) retain or exclude it from the confirmed T set; (2) set F or L as the reclassification target for excluded episodes; and (3) override the preceding and following states(F, L, T, or the session boundary). Review table applies only to classifier-identified T episodes; F and L assignments were indirectly available for review in state correction stage (Section 2.10). The decisions thus fed state correction and session-level metrics report.

### 2.10. State correction engine and reclassification

P5 was re-executed on the stored segment table and the same seed. Confirmed episodes are identified by the onset frame of the first T segment of each contiguous T run. At re-execution only the T segment that starts at a confirmed onset keeps T. Every other T segment, that is, the further segments of a multi-segment episode and all segments of excluded episodes, is assigned the reclassification target of the excluded episode with the same onset where one exists, and F otherwise. Segments set to F in this way can be returned to T by gap-level correction (below). The T-subcluster module (Section 2.13) therefore operates on one segment per confirmed episode.

Inter-episode gaps, i.e. frame intervals between consecutive retained T episodes, were then evaluated for state correction. For each pair of adjacent episodes, the effective following state of the preceding episode and the effective preceding state of the later one were compared. Effective states were taken from rater overrides, where present, and the automatically assigned context otherwise. When both states were identical, the intervening gap was eligible for reassignment to that state. Leading and trailing intervals were evaluated from the first episode’s preceding state and the last episode’s following state. No maximum gap duration was imposed. Raters could preview tentative corrections without committing them and could individually secure eligible gaps (Fig. 1). All eligible corrections were otherwise applied by default at re-execution, irrespective of whether they had been previewed or modified. Applied corrections (interval, duration, target) are listed per rater in Supplementary Table.

**Figure 1.**
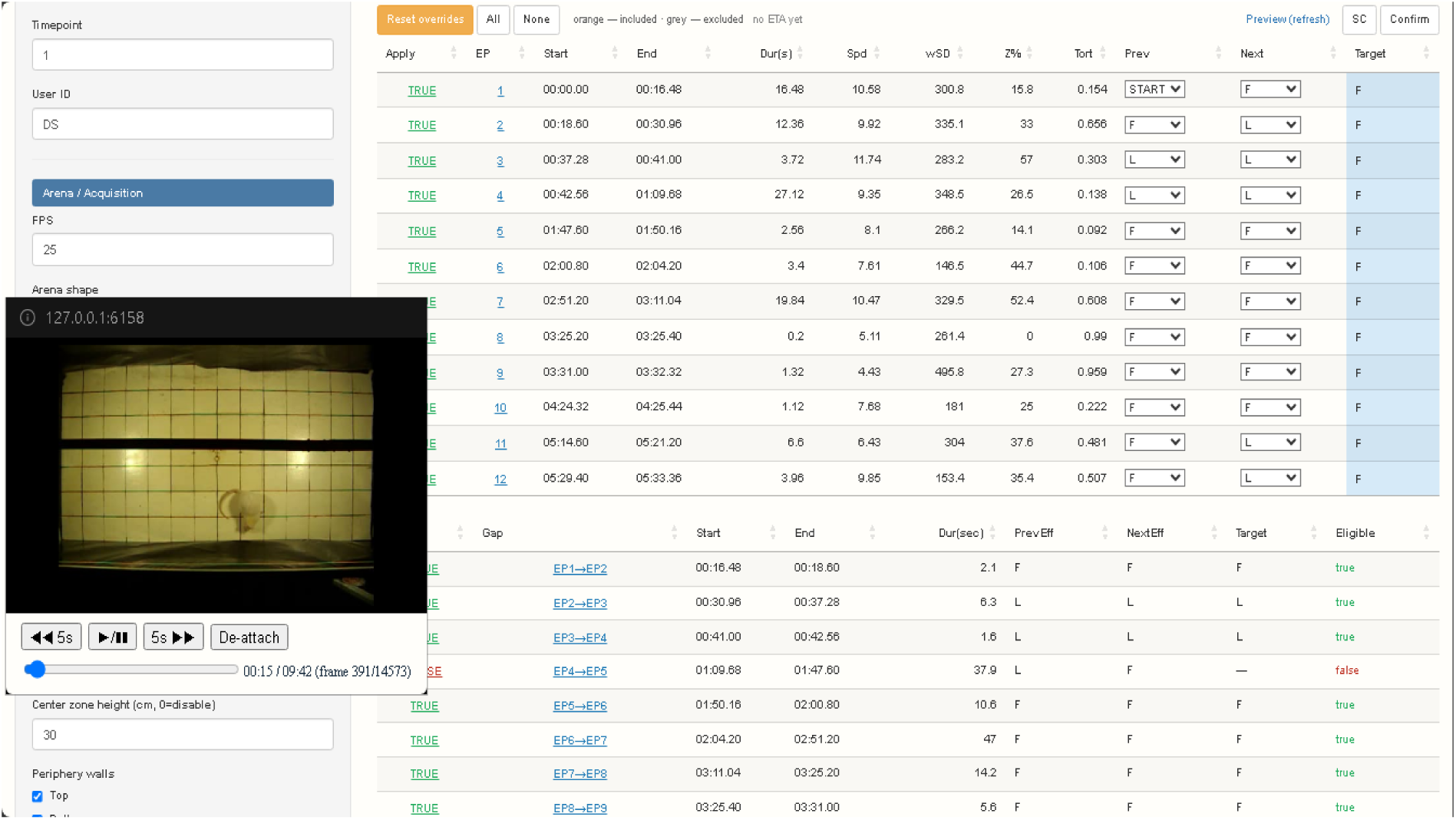
Adjudication interface and workflow. Panels: T-episode review table with retain/exclude, target (if excluded) and context-override controls (reset overrides, all, none); video-synchronised frame scrubber; gap-candidate table with eligibility-governed inclusion flags with state correction (SC) lock. Abbreviations: T, transitional kinematic state. **Column fitting of images** **Figure 1: 1 column**

The kinematic plausibility of inter-episode gaps reassigned to F was assessed post hoc. Mean gap velocity was compared with the 10th percentile of positive frame-wise velocities (a percentile-based freezing criterion, adapted from Zanni et al., 2025) and with the median plus three median absolute deviations (MAD) of velocities of natively classified F segments (≥3 required). Threshold violations were logged as diagnostic flags and did not alter the state vector. Rather than a standalone assessment of classification accuracy, this procedure served as an independent kinematic plausibility check of gap reassignment. The state vector, episode-context fields and session-level metrics were subsequently recomputed and fed session-level metrics report.

### 2.11. Session-level metrics

From the final P7 state vector (Section 2.10) state durations and proportions were determined for F, T and L. F episodes were binned by duration (1-<4, 4-<7, 7-<11 and ≥11 s), corresponding to the labels 1-3, 4-6, 7-10 and >10 s, and each bin’s contribution was expressed as a percentage of session duration (n × Δt), with 95% percentile bootstrap confidence intervals (CIs; B = 1,000, seed 42) obtained by resampling all F episodes with replacement and recomputing the four bin percentages in each replicate.

Spatial metrics were determined on grid of bin width *b* cm (Table 1; circular arena: polar layout, Section 2.2): total distance; thigmotaxis (proportion of valid frames in the peripheral zone; centre and periphery time; centre entries (transitions into the centre zone, with one entry subtracted when the first position was central; spatial coverage; Shannon entropy of bin occupancy (normalised by log_2_(N), where N is the number of valid spatial bins; and home-base time (dwell in the most-occupied bin). Zone-dependent measures were determined only where the zone was specified (Table 1).

### 2.12. Global transition

A 3 × 3 state-transition matrix over {F, T, L} was constructed from the run-length-encoded P7 state vector and normalized by row. Shannon entropy (bits) was determined for each row-wise transition distribution. Overall transition entropy was defined as weighted mean of row entropies, with weights proportional to visits to each state. For each T episode the subsequent state was recorded as F (respective count F_n_) or L (count L_n_). The unsmoothed transition ratio F_n_ / L_n_ is defined only for L_n_ > 0. L_n_ = 0, the Lidstone-smoothed proportion was defined with α = 0.5:

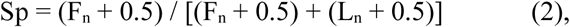

where Sp denotes the estimated proportion of T episodes followed by F after Lidstone smoothing.

### 2.13. T-subcluster analysis

The analysis depends on the number of confirmed T segments, nT, entering the module: one segment per confirmed T episode, namely the first T segment of the episode (Section 2.10). For nT = 0 processing was omitted; for 1 ≤ nT ≤ 3 all segments were assigned to a single subtype (T1) without clustering statistics. For nT ≥ 4 clustering was performed as follows. In the remainder of Section 2.13 and in Section 3.3, the units entering the clustering are these confirmed T segments.

Displacement persistence (mean dot product of consecutive unit displacement vectors; ≈ 1 straight, ≈ -1 frequent reversal) and turning-point descriptors were determined per segment. For turning-point analysis, the within-episode angular-velocity trace was processed after setting non-finite and values exceeding 1,800 deg·s^-1^ to zero. The resulting trace was smoothed using a cubic smoothing spline with degrees of freedom df = max[3, ⌊*n*/5⌋], where *n* is the number of frames in the episode.

Local maxima exceeding the smoothed angular velocity by 0.5 SD were identified as turn peaks to a minimum inter-peak separation of max(3 frames, 0.3 s). Episodes shorter than 0.5 s were excluded from turn-peak analysis. Descriptors were turn-peak count, mean peak amplitude, coefficient of variation (CV) of inter-peak-intervals, spikiness (maximum peak amplitude divided by mean active frame Ω), angular velocity skewness and a heuristic bimodality indicator(≥2 peaks, defined inter-peak CV, active-frame Ω CV > 1.2) The set of metrics was descriptive only and not used in the clustering feature matrix.

The clustering matrix comprised the five features (Section 2.8) recomputed for confirmed T population (with missing values median-imputed). Displacement persistence was used in the subsequent composite score (see below). Displacement persistence, turn-peak descriptors were excluded for mixture fitting.

The maximum candidate number of subclusters was defined as maxK = min(4, ⌊*n*T/2⌋). BIC was evaluated for G = 2 to maxK components and its maximizer was the default (with operator override available). Thus, with nT ≥ 4 the candidate range was restricted to G ≥ 2, as a single-cluster solution was not considered by BIC selection. The partition is therefore exploratory, and the existence of distinct subtypes is not inferred from the selected mixture solution.

Principal component analysis (PCA; centred and scaled; prcomp) was performed on mean velocity, displacement rate and displacement persistence. The first principal component (PC1) was retained as the composite activity score (negated if the velocity loading was negative, such that higher scores corresponded to greater locomotor activity). If PCA was infeasible (e.g. <3 episodes or zero velocity variance) mean velocity was used as a substitute. For ordinal, activity-based subtype assignment, components were ranked by mean composite activity scores and labeled T1 (lowest) to Tk (highest).

The simplified silhouette (Section 2.8) was determined for the selected K and each K in 2…maxK. Segments were resampled with replacement (*B* = 1,000; seed 42). For each bootstrap iteration, the GMM was refitted at the selected K, all original segments were classified, components were relabeled by composite rank, with the same PC1 sign convention applied, and assignment confidence was defined as the proportion of iterations matching the original assignment (stable: ≥ 0.7).

Rank robustness was assessed by recalculating the three-feature composite activity score (mean velocity, displacement rate, and persistence) after sequential omission of each feature (leave one out, LOO). For each of the three resulting reduced composites, cluster-mean activity rankings were compared with those obtained from the full composite using Spearman’s rank correlation. The mean of the three LOO correlation coefficients was reported (Table 7, Section 3.3).

A (K + 2) × (K + 2) over {F, L, T1…Tk} transition-count matrix was constructed from the run-length-encoded subtype sequence and row-normalized in order to obtain transition probabilities. Transition entropy (*H*, bits) was defined as the visit-frequency-weighted mean of row-wise Shannon entropies: *H =* -*Σ_i_ ω_i_ Σ_i_ p_ij_* log_2_ *p_ij_*, where *p* denotes the probability of transition from state *i* to state *j*, and *ω* is the relative visit frequency of state *i*. The stationary distribution was estimated by power iteration (Table 3), with a maximum of 2,000 iterations and a convergence tolerance of 10^-9^. A per-subtype suppression ratio was determined for each subtype as the number of transitions from T *_i_* to F divided by the number of transitions from T*_i_* to L. Confirmed T segments separated by ≤2 s (2 × fps frames), with intervening frames classified only T or L, were grouped into macro-episodes and their ordinal position recorded.

### 2.14. Robustness and sensitivity analyses

The analyses are summarized in Table 4.

**Table 4.** Robustness, sensitivity and agreement analyses.

| **Analysis** | **Perturbation or input** | **Reference** | **Metrics** |
|---|---|---|---|
| Feature ablation | GMM refitted omitting one of five features | Full-feature fit (segment table) | ARI |
| Velocity-threshold-based existing method | Frame-wise P10/P60 velocity thresholds | D.S. reference vector (P7) | Observed and chance agreement, κ |
| Classifier output (P5) | Unadjudicated state vector | D.S. reference vector (P7) | Frames unchanged by adjudication (%) |
| Reproducibility | Re-execution of P5 and P7 (seed 42) | Stored P5 and P7 | Frames differing |
| Sensitivity: R | R = 23, 91 (99 in the ant session), 199, 499 | Base P5 | Changepoint matching, κ, ARI |
| Sensitivity: resolution | Unfused 5 Hz or 10 Hz candidate set of the base run passed directly to P5 | Base P5 | As above |
| Sensitivity: scaling | GMM on z-scored features | Base P5 | As above |
| Sensitivity: seed | e.divisive seeds 1-10; repeat of seed 42 | Base P5 | As above; mean/min κ vs base and pairwise |
| Agreement with the reference | O.M. and A.B. adjudication | D.S. reference vector (P7) | Accuracy, Cohen's κ, per-state recall and precision; episode-level agreement; Fleiss' κ and Gwet's AC1 (supplementary) |

Abbreviations: AC1, Gwet’s agreement coefficient, ARI, adjusted Rand index; GMM, Gaussian mixture model; κ, Cohen’s, Fleiss’ agreement coefficient; P5, kinematic classification stage; P7, adjudication stage; P10/P60, 10th/60th percentiles; R, permutation count; T, transitional kinematic state.

#### 2.14.1. Feature ablation

The GMM (G = 3) was refitted five-fold on the segment table, each time omitting one feature. Partition agreement with the full-feature model was quantified by the adjusted Rand index (ARI; Hubert and Arabie, 1985). ARI measures robustness of the partition, not accuracy. Descriptive, non-validated thresholds <0.5, 0.5-0.8 and ≥0.8 enabled labelling “large”, “moderate” and “little” influence.

#### 2.14.2. Comparison with a velocity-threshold method

Frame-wise thresholds were defined by the 10^th^ and 60^th^ percentiles of finite velocity values among frames with available classifications: F if ≤P10, L if ≥P60, T otherwise. The threshold-derived labels were scored against the reference P7 vector of rater D.S., by observed agreement, chance-expected agreement and Cohen’s κ (Cohen, 1960). Because the reference is obtained by adjudicating the P5 output, this proportion is not independent of P5 and describes the correction burden; the threshold labels are independent of P5. The unadjudicated classifier output (P5) was scored against the same reference as the proportion of frames left unchanged by adjudication. Because the reference is obtained by adjudicating the P5 output, this proportion is not independent of P5 and describes the correction burden; the threshold labels are independent of P5. The realized thresholds are reported per session (P10 equals 0 when more than 10% of frames have zero velocity).

#### 2.14.3. Reproducibility

The procedure involved assessment of repeatability under identical input, configuration and environment, not reproducibility across installations. Classification (P5) was re-executed on the stored segment table with identical seed and compared frame by frame with the stored P5 vector. P7 output was re-derived by re-applying the stored adjudication decisions (confirmed episodes, reclassification targets, gap-apply flags) and compared with the corresponding locked P7 vector.

#### 2.14.4. Segmentation and classification sensitivity

Relative to the base run (P4), variability was assessed in (i) the e.divisive permutation count (*R* = 23, 91, 199, 499; the first coincides with the base; *R =* 99 replaced *R* = 91 in the ant session); (ii) the resolution architecture: the fine (10 Hz) or the coarse (5 Hz) e.divisive candidate set of the base run, i.e. the two segmentations whose union enters fusion (Section 2.7.3), passed directly to P5 without pooling or fusion (both sets come from the same run, with the same *R* and seed, so they are deterministic components of the base run and not separately selected settings); (iii) feature scaling (GMM on z-scored features); (iv) repetition with the base seed; and (v) the e.divisive seed (1-10). Changepoints were matched one-to-one by greedy nearest matching within one coarse window (round(fps/5) frames; 5 frames, 0.2 s, at 25 fps). The sensitivity report (Supplementary Table) includes the number of matched changepoints, the changepoint Jaccard index, m/(n_base_ + n_variant_ - m), the label-sensitive frame-wise Cohen’s κ and label-insensitive ARI between state vectors, and across seeds – the mean and minimum κ against the base and the mean and minimum pairwise κ. Agreement between variants quantifies stability, not accuracy.

### 2.15. Agreement with the reference adjudication

The states F, T and L are assigned by the classifier and confirmed or corrected during adjudication (Sections 2.9-2.10). The adjudicated P7 state vector of rater D.S., confirmed against synchronized video, was designated the reference for each session. The decisions of raters O.M. and A.B., who reviewed the same classifier output blind to each other, were converted to frame-wise state vectors and scored against it by (i) frame-wise accuracy, i.e. the proportion of identical labels; (ii) Cohen’s κ (Cohen, 1960); (iii) per-state recall and precision with the reference as truth; and (iv) agreement at the level of P5 T episodes, taking the final state of an episode as the modal label of a rater’s vector within it. The reviewed domain (P5 T episodes plus inter-episode gaps) extended over the whole recording in every session, so frame-wise agreement refers to the whole recording and no block bootstrap was applicable; no confidence intervals were computed. Fleiss’ κ (Fleiss, 1971), Gwet’s AC1 (Gwet, 2008), the minimum pairwise κ and the proportion of unanimous frames among the three raters are given as supplementary descriptors; AC1 remains defined when raters use a single category. All raters were developers of the system, and the reference is the adjudication of one of them. Agreement with the reference therefore measures the reproducibility of adjudication decisions and not external validity.

### 2.16. Data and code availability

Raw centroid trajectories of the five sessions and Supplementary Table, which contains all results reported here, the sensitivity report, the adjudication reports with the applied gap corrections, the run configurations and the computation records, and output trajectory and dwell heatmap plots are deposited in Zenodo (https://zenodo.org/records/25160235) under a CC BY 4.0 license. Source recordings are available from the repositories cited in Section 2.1. The SMKA source code is not deposited: it is the subject of a pending utility-model application (no. u202603918) and a registered copyright (no. 151507). The code is subject to the applicable terms, to other researchers on reasonable request to the corresponding author.

## 3. Results

Results are reported for the five sessions described in Table 1. Each taxon is represented by a single recording, so all values are descriptive and no between-taxon or between-condition inference has been drawn. Session-level values refer to the reference adjudication, the P7 state vector of rater D.S. (Section 2.15); agreement of the other two raters, O.M. and A.B., with this reference is reported in Section 3.7. All values are tabulated in the Supplementary Table.

### 3.1. Tracking quality, segmentation and classification output

All five sessions passed coordinate screening with no flagged frames (mf = 0.0%; Table 5); so no session was down-graded or excluded. The grade reflects detected coordinate artifacts only; it does not assess identity switches, drift or positional bias (Section 2.4).

With the fixed settings (dual-stage fusion, R = 23, seed 42; Section 2.3), e.divisive returned 16/16 (ant), 5/10 (zebrafish), 47/19 (mouse), 41/27 (rat) and 49/31 (fly) changepoints at 10/5 Hz. Pooling gave 32, 15, 64, 66 and 75 candidate boundaries, of which the fusion stage retained 12, 8, 36, 33 and 50 and merged 20, 7, 28, 33 and 25, i.e. 33% (fly) to 63% (ant) of the pooled candidates (Table 5). The retained boundaries produced 13, 9, 37, 34 and 51 segments, with mean durations of 18.4, 27.7, 8.1, 10.6 and 6.5 s. Because the count of segments entering the three-component GMM was low in the ant and zebrafish sessions (13 and 9 segments, five features), the fit in these sessions rests on few observations.

The BIC determined for G = 2-5 as a diagnostic favored G = 2 (ant), G = 4 (zebrafish), G = 5 (mouse, rat, fly); the fixed G = 3 was not the BIC optimum in any session. The simplified silhouette index of the three-state partition was 0.43 (ant), 0.22 (zebrafish), 0.27 (mouse), 0.36 (rat), and 0.40 (fly). These values describe the partition and are not evidence of behavioral validity (Section 2.8).The classifier (P5) assigned 5/4/4 (ant), 2/4/3 (zebrafish), 7/20/10 (mouse), 12/15/7 (rat) and 18/27/6 (fly) segments to F/T/L. Contiguous T segments form T episodes, the unit of review; the 4, 4, 20, 15 and 27 T segments formed 3, 4, 9, 12 and 19 episodes.

**Table 5.**
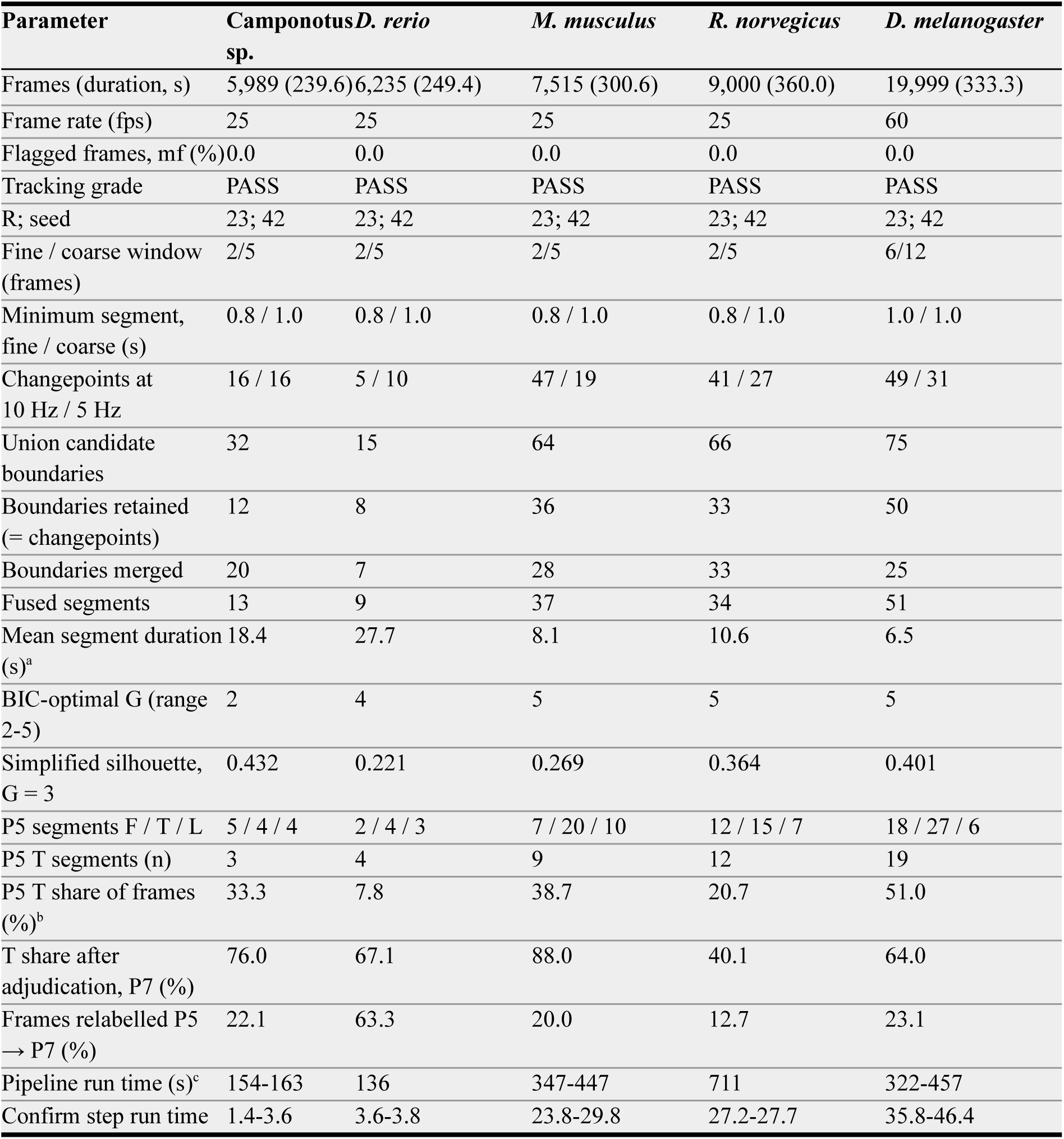
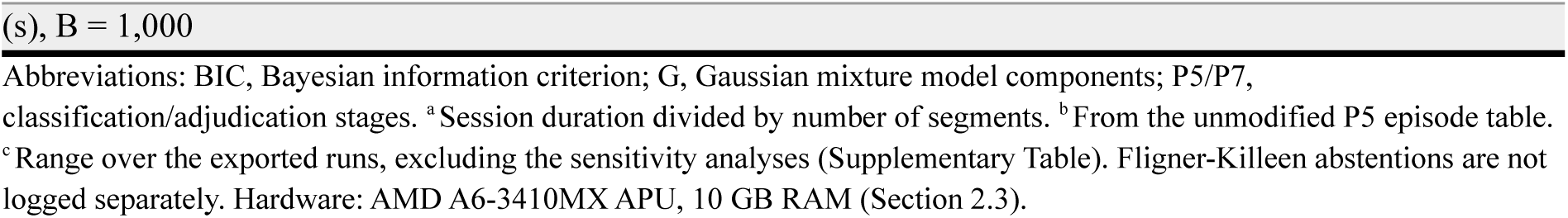
Per-session tracking quality, processing settings and classifier output.

Before adjudication, the classifier assigned T to 7.8% (zebrafish), 20.7% (rat), 33.3% (ant), 38.7% (mouse) and 51.0% of frames (fly). After review and gap-level correction (P7), T occupied 67.1, 40.1, 76.0, 88.0 and 64.0% of the session (Table 5). Adjudication left 77.9% (ant), 36.7% (zebrafish), 80.0% (mouse), 87.3% (rat) and 76.9% (fly) of the P5 frames unchanged. Because only the first T segment of each confirmed episode keeps T at re-execution (Section 2.10), the T state in P7 consists of these segments and the gaps reassigned to T. Applied gap corrections (Supplementary Table) were three in the ant (two to T, 102.3 s; one to F, 57.5 s), three in the zebrafish (two to T, 152.9 s; one to F, 69.8 s), seven in the mouse (six to T, 148.1 s; one to F, 24.5 s), three in the rat (all to T, 69.8 s) and nine in the fly (two to T, 43.1 s; seven to F, 84.1 s). In the zebrafish the two T-target gaps (96.2 and 56.7 s), made eligible by the rater’s context overrides of episodes 3 and 4, account for the entire net relabeling (T share 7.8% to 69.1%). Due to its low episode count, the change was relatively largest in the zebrafish session: the two T-target gaps (96.2 and 56.7 s), made eligible by the rater’s context overrides of episodes 3 and 4, account for 61.3 of the 63.3 percentage points of relabeled frames, the remainder being the 4.96 s episode 1, which the rater excluded and reclassified to L. In these sessions the T state in P7 is therefore in part a product of the adjudication rules and never a direct classifier output.

On the stated hardware computation duration varied from 136 to 711 s per session before adjudication, and the adjudication execution with B = 1,000 bootstrap iterations took 1.4-46 s (Table 5). Runtime did not increase monotonically with the number of frames (e.g., fly, 19,999 frames: 322-457 s; rat, 9,000 frames: 711 s; zebrafish, 6,235 frames: 136 s), or the number of union candidates (75 in the fly, 66 in the rat). All run times, frame counts, candidate counts and segment counts are tabulated per run in Supplementary Table.

### 3.2. Session-level metrics and transition structure

Session-level metrics are given in Table 6. They are descriptive: the five recordings differ in species, arena geometry, frame rate, zone definition and recording view, and the periphery width and spatial bin were set per session (Table 1). Between-taxon differences in Table 6 must not be interpreted as effects.

The F state share of the session ranged from 11.3% (mouse) to 58.6% (rat); it was 24.0% in the ant, 30.9% in the zebrafish and 33.7% in the fly. F episodes were few and long in the ant (one episode, 57.5 s), zebrafish (two; median 38.5 s) and mouse (two, 24.5 and 9.6 s; median 17.0 s). The rat session contained nine F episodes (median 14.2 s) distributed over all four duration bins, with the >10 s bin accounted for 51.5% of the session (95% CI 17.0-88.0%; Table 6). The fly session contained 17 F episodes with a median of 2.8 s (mean 6.6 s); the 1-3 s, 4-6 s and >10 s bins accounted for 6.2, 1.9 and 25.5% of the session (CI 7.9-48.0% for >10 s) and no episode fell in the 7-10 s bin. Percentile bootstrap intervals based on 1-9 episodes are wide and are undefined for a single episode (ant); or the two mouse episodes they span 0 to the maximum attainable value of each bin.

L state was rare: 0% of the session in the ant and zebrafish, 2.0% in the zebrafish (one episode, 5.0 s), 0.7% in the mouse (one episode, 2.0 s), 1.2% in the rat (two episodes, 4.5 s) and 2.3% in the fly (three episodes, 7.8 s). T accounted for 40-88% of every session. In these recordings the three-state scheme therefore operated predominantly as an F/T partition with sparse L episodes.

Transition structure (Table 6) was likewise sparse. In the global 3 × 3 matrix of the P7 state vector, F was always followed by T in all F transitions of the ant, zebrafish and rat (F→T: 1, 2 and 8; F→L never observed); in the mouse F was followed once by T and once by L, and in the fly 14 times by T and three times by L. T was followed by F in 1, 1, 2, 7 and 16 cases and by L in 0, 0, 0, 2 and 0 cases (ant, zebrafish, mouse, rat, fly). L was followed by F in the zebrafish, rat (twice) and fly (once), and by T in the mouse and fly (twice). The weighted transition entropy was 0.00 bits in the ant and zebrafish (F-T alternation, preced in the zebrafish by one L episode) and 0.36-0.40 bits in the mouse, rat and fly. The Lidstone-smoothed coefficient Sp was 0.75, 0.75, 0.83, 0.75 and 0.97, determined from 1, 1, 2, 9 and 16 T-originating transitions (Fn/Ln = 1/0, 1/0, 2/0, 7/2, 16/0). With Ln = 0, which applied to four of the five sessions, Sp is fixed by the count alone, (Fn + 0.5)/(Fn + 1): 0.75 for one, 0.83 for two and 0.97 for 16 outgoing F transitions. In the present data Sp is an inference from the counts and is not a test of Sp against any behavioral measure which is beyond scope.

Spatial metrics (Table 6) were determined post hoc from the smoothed centroid and were not used in classification. The proportion of frames in the periphery band was 73.5% (ant), 67.7% (mouse), 85.1% (rat) and 78.6% (fly). In the zebrafish side-view recording the designated zone was the bottom wall, so the 39,3% corresponds to occupancy of the lowest 5 cm of the water column and are be comparable with wall proximity in overhead arenas. Normalized spatial entropy was 0.79 (ant), 0.71 (zebrafish), 0.88 (mouse), 0.42 (rat), and 0.83 (fly), with arena coverage of 90.0, 56.7, 100, 35.7 and 93.3% of spatial bins. Because bin size and bin count differ among sessions (30 -98 cells; 45 polar cells in the fly), these values are not comparable between sessions.

**Table 6.** Session-level metrics by taxon.

| **Metric** | ***Camponotus* sp.** | ***D. rerio*** | ***M. musculus*** | ***R. norvegicus*** | ***D. melanogaster*** |
|---|---|---|---|---|---|
| Total distance (m) | 2.90 | 11.18 | 10.28 | 9.36 | 3.06 |
| Mean speed (SD), cm·s<sup>-1</sup> | 1.21 (1.05) | 4.48 (4.69) | 3.42 (4.94) | 2.60 (6.35) | 0.92 (0.97) |
| CV of speed | 0.87 | 1.05 | 1.44 | 2.44 | 1.06 |
| F, s (% of session) | 57.5 (24.0) | 77.0 (30.9) | 34.1 (11.3) | 211.0 (58.6) | 112.3 (33.7) |
| T, s (%) | 182.0 (76.0) | 167.4 (67.1) | 264.5 (88.0) | 144.5 (40.1) | 213.2 (64.0) |
| L, s (%) | 0 (0) | 5.0 (2.0) | 2.0 (0.7) | 4.5 (1.2) | 7.8 (2.3) |
| Episodes, F / T / L | 1 / 2 / 0 | 2 / 2 / 1 | 2 / 3 / 1 | 9 / 9 / 2 | 17 / 17 / 3 |
| F duration, mean / median (s) | 57.5 / 57.5 | 38.5 / 38.5 | 17.0 / 17.0 | 23.4 / 14.2 | 6.6 / 2.8 |
| F bin 1-<4 s, % [95% CI] | 0 [0-0] | 0 [0-0] | 0 [0-0] | 0.59 [0-1.77] | 6.24 [3.54-8.79] |
| F bin 4-<7 s, % [95% CI] | 0 [0-0] | 0 [0-0] | 0 [0-0] | 1.56 [0-4.67] | 1.92 [0-5.76] |
| F bin 7-<11 s, % [95% CI] | 0 [0-0] | 0 [0-0] | 3.19 [0-6.39] | 4.94 [0-11.88] | 0 [0-0] |
| F bin ≥11 s, % [95% CI] | 24.0 [n/a] | 30.9 [11.7-50.0] | 8.14 [0-16.29] | 51.5 [17.0-88.0] | 25.5 [7.9-48.0] |
| Sp (F<sub>n</sub> / L<sub>n</sub>) | 0.75 (1/0) | 0.75 (1/0) | 0.83 (2/0) | 0.75 (7/2) | 0.97 (16/0) |
| Unsmoothed F<sub>n</sub> / L<sub>n</sub> | undefined | undefined | undefined | 3.5 | undefined |
| Global transition entropy (bits) | 0.00 | 0.00 | 0.40 | 0.36 | 0.39 |
| Periphery occupancy (%)<sup>a</sup> | 73.5 | 39.3 | 67.7 | 85.1 | 78.6 |
| Centre time (s) / entries | 0.6 / 2 | zone disabled | 6.8 / 6 | 33.7 / 5 | 20.6 / 7 |
| Spatial entropy (normalised) | 0.786 | 0.711 | 0.875 | 0.419 | 0.831 |
| Spatial coverage (% of bins) | 90.0 | 56.7 | 100 | 35.7 | 93.3 |
| Home-base time (s) | 60.7 | 65.0 | 35.0 | 153.2 | 37.7 |
| Mean tortuosity (1 s window) | 0.782 | 0.789 | 0.803 | 0.868 | 0.772 |
| Mean active angular velocity (deg·s<sup>-1</sup>) | 345 | 69 | 213 | 257 | 658 |

Abbreviations: CV, coefficient of variation; F, freezing (operational label); T, transitional kinematic state; L, locomotion (operational label); Sp, Lidstone-smoothed proportion of T-originating transitions directed to F (α = 0.5). <sup>a</sup> Bottom-wall band for *D. rerio* (side view); peripheral band for the other sessions. State durations, episode counts, F-duration statistics, Sp and transition entropy were recomputed from the D.S. state runs (Supplementary Table); the Cis of the mouse bins were obtained by percentile bootstrap (B = 1,000) on the two F episodes.

### 3.3. T-subclusters

Subclustering was only performed where at least four T segments were confirmed (Section 2.13; one segment per confirmed episode). In the ant (nT = 3) and zebrafish (nT = 3, after three raters excluded the 4.96 s T episode at the start of the session and reclassified it to L) all T segments were assigned to a single subtype (T1) without clustering statistics (Table 7). In the mouse (nT = 9), rat (nT = 12) and fly (nT = 19) the BIC selected K = 4, K = 3 and K = 4 from the candidate range 2-4. nT is smaller than the number of T episodes in P5 (4, 20, 15 and 27 in the zebrafish, mouse, rat and fly; Table 5), because the further segments of multi-segment episodes, and all segments of excluded episodes, are reassigned at confirmation (Section 2.10).

In the mouse and fly, the selected K equals the upper limit of the candidate range, maxK = min(4, ⌊nT/2⌋) = 4, and the BIC was still rising from K = 3 to K = 4 (mouse -44.3 to 4.8; fly -137.0 to -99.7), so an optimum was not bracketed within the range examined. In the rat, K = 3 maximized the BIC although the simplified silhouette was higher at K = 4 (0.56 against 0.45). Cluster sizes were 1/1/2/5 (mouse), 2/4/6 (rat) and 1/8/4/6 (fly). Two of the four mouse subtypes and one fly subtype consisted of a single episode; for a single-member cluster a(i) = 0 and s(i) = 1 by construction. The overall silhouette of 0.58 (mouse) includes two segments scoring 1 (the mean of the nine per-segment values reproduces the reported index), and the fly singleton is an episode of 0.1 s (six frames), shorter than the nominal minimum segment length. Bootstrap assignment confidence was low: mean 0.58 (mouse), 0.54 (rat) and 0.45 (fly), with 44.4% (4 of 9), 8.3% (1 of 12) and 5.3% (1 of 19) of segments reaching the 0.70 criterion; the one stable fly segment is the singleton. Mean confidence per subtype ranged 0.45-0.97 in the mouse, 0.50-0.64 in the rat and 0.28-0.80 in the fly. The LOO rank robustness was 0.93 (mouse), 0.83 (rat) and 1.00 (fly), but it is computed from only three or four cluster means and can take few distinct values.

Kinematic profiles of the subtypes were ordered by the PC1 composite and not by speed. In the mouse, T1 and T2 (single episodes of 2.2 and 13.0 s) had low speed (2.17 and 1.71 cm·s^-1^) and 59% and 41% zero-velocity frames, whereas T3 and T4 had higher speed (5.73 and 5.65 cm·s^-1^), higher displacement rate (3.86 and 4.47 cm·s^-1^) and fewer zero-velocity frames (32% and 21%); the heuristic bimodality flag was raised for one T3 and two T4 segments. In the rat, T2 and T3 had similar mean speed (9.06 and 9.40 cm·s^-1^) and differed in displacement rate (4.52 versus 7.04 cm·s^-1^) and zero-velocity frames (47.9% versus 23.5%). Rat T1 comprised two segments of mean duration 0.76 s, shorter than the nominal minimum segment length (0.8-1.0 s); this, like the 0.1 s fly singleton, is compatible with pooled boundaries from the two resolutions lying closer together than either resolution’s minimum (inference from the pooling rule, Section 2.7.3). In the fly, T4 (six episodes, 78.6 s) had the highest speed (1.64 cm·s^-1^), displacement rate (1.46 cm·s^-1^) and persistence (0.96) and the fewest zero-velocity frames (8.6%), whereas T2 and T3 (eight and four episodes) had similar speed (1.02 and 1.10 cm·s^-1^). Per-subtype suppression ratios were defined only where T→L transitions occurred (mouse T4, rat T2 and T3), and rest on two to four outcomes.

The data do not support reading these partitions as discrete behavioral subtypes which is beyond scope and future work direction. Those present are exploratory groupings of 9-19 episodes with limited bootstrap stability.

**Table 7.** T-subcluster summary per session.

| **Metric** | ***Camponotus* sp.** | ***D. rerio*** | ***M. musculus*** | ***R. norvegicus*** | ***D. melanogaster*** |
|---|---|---|---|---|---|
| Confirmed T segments, nT | 3 | 3 | 9 | 12 | 19 |
| Candidate range (maxK) | not clustered (nT < 4) | not clustered (nT < 4) | 2-4 | 2-4 | 2-4 |
| Selected K | 1 (T1) | 1 (T1) | 4 | 3 | 4 |
| BIC at K = 2 / 3 / 4 | n/a | n/a | -54.8 / -44.3 / 4.8 | -179.1 / -120.0 / -183.1 | -146.4 / -137.0 / -99.7 |
| BIC gap to second-best K | n/a | n/a | 49.1 | 59.2 | 37.3 |
| Silhouette at K = 2 / 3 / 4 | n/a | n/a | 0.51 / 0.69 / 0.58 | 0.20 / 0.45 / 0.56 | 0.24 / 0.18 / 0.36 |
| Silhouette at selected K | n/a | n/a | 0.580 | 0.448 | 0.360 |
| Cluster sizes (T1<sub>1</sub>…Tk) | 3 | 3 | 1 / 1 / 2 / 5 | 2 / 4 / 6 | 1 / 8 / 4 / 6 |
| Mean bootstrap confidence (B = 1,000) | n/a | n/a | 0.577 | 0.542 | 0.446 |
| Stable segments, confidence ≥ 0.70 (%) | n/a | n/a | 44.4 | 8.3 | 5.3 |
| Rank robustness (mean LOO) | n/a | n/a | 0.933 | 0.833 | 1.000 |
| PC1 variance (%) | 75.9 | 93.7 | 83.6 | 56.7 | 80.1 |
| Macro-episodes | 3 | 3 | 9 | 11 | 19 |
| Time in highest-activity subtype (% of session) | 33.3 | 5.8 | 20.6 | 11.0 | 23.6 |

Abbreviations: BIC, Bayesian information criterion; LOO, leave-one-out; PC1, first principal component of the composite activity score. n/a: not computed by design. The time share of subtypes covers T segments only (ant: 79.8 s); it is smaller than the T share after gap correction (Table 6).

### 3.4. Sensitivity of segmentation and classification

Variants were compared with the base run (*R* = 23, seed 42) by changepoint matching within one coarse window (0.2 s), the changepoint Jaccard index and the frame-wise Cohen’s κ and ARI of the F/T/L vectors (Section 2.14.4; Table 8; Supplementary Table). Agreement between variants quantifies stability and not accuracy.

#### 3.4.1. Permutation count

The base run (*R* = 23) produced fewer changepoints than every run with a larger permutation count in all five sessions: 8 versus 14-15 (zebrafish), 12 versus 18 (ant), 33 versus 38-49 (rat), 36 versus 56-63 (mouse) and 50 versus 59-60 (fly; Table 8). Most base changepoints were also present at higher *R* (8 of 8 in the zebrafish; 11 of 12 in the ant; 49 of 50 in the fly; 31-33 of 36 in the mouse; 28-31 of 33 in the rat), so the *R* = 23 set was largely a subset of the larger sets. This is consistent with the rejection rule of the permutation test: with *R* = 23 a boundary is accepted only if the observed statistic exceeds all 23 permuted statistics (minimum attainable p = 1/24), whereas *R* = 499 admits up to 24 exceedances at the same α = 0.05 (inference from Section 2.7.2). The Jaccard index between the base and the higher-*R* changepoint sets was 0.46-0.82; the proportional increase in changepoints was smallest in the fly (18-20%) and largest in the zebrafish (75-88%).

Changepoint counts stabilized at high *R* in four sessions and not in the fifth. In the ant, *R* = 99, 199 and 499 produced identical results (18 changepoints); in the zebrafish *R* = 199 and 499 were identical (15); in the fly the count stayed at 59-60 for R ≥ 91; in the rat it changed little (48 to 49). In the mouse it continued to rise (56, 57, 63) while the number of matched base changepoints fell (33, 32, 31), so no plateau was reached by *R* = 499 in that session.

The label-sensitive κ and the label-invariant ARI diverged in two sessions. In the zebrafish, κ was 0.17 at *R* ≥ 91 whereas ARI was 0.90-0.91; in the rat at *R* ≥ 199, κ was -0.27 and -0.25 whereas ARI was 0.71-0.72. In the fly the two agreed (κ 0.80-0.81, ARI 0.86-0.87). Because GMM components are labeled by the rank of their mean velocity, a modest change in the partition can permute the F/T/L labels of whole segments and lower κ more than ARI. Analysis of the state-vector cross-tabulations of the variants was beyond scope and remains future work.

No tested *R* > 23 reproduced the *R* = 23 segmentation, and the larger counts gave 1.2-1.9 times as many changepoints (Table 8). *R* = 23 is the lowest count that satisfies the precision criterion (Section 2.7.2), it yields the shortest segment tables (8-50 retained boundaries against 14-63 at higher *R*), and its boundaries are largely contained in the sets obtained at higher R. Because the adjudicated vector and not the segmentation determines the final states, the operative requirement of the segmentation stage is an adjudicable segment table at low computational load and not a converged optimum, and *R* = 23 was retained for all sessions as the heuristic operating value. The data support this choice as an operating value; they do not identify a statistical optimum.

#### 3.4.2. Resolution architecture, feature scaling and seed

No unfused candidate set reproduced the fused base set.. The unfused 5 Hz and 10 Hz sets contained 16 and 16 changepoints (ant), 10 and 5 (zebrafish), 19 and 47 (mouse), 27 and 41 (rat) and 31 and 49 (fly), against 12, 8, 36, 33 and 50 in the fused base (Table 8). The Jaccard index against the base was 0.31-0.87, and κ ranged from -0.16 (ant, 10 Hz set) to 0.95 (zebrafish, 10 Hz set). The fused set lay between the two unfused sets in the mouse and rat sessions, below both in the ant and just above both in the fly, where it was close to the single 10 Hz set (46 of 49 changepoints matched; κ 0.83).

Refitting the GMM on z-scored features left the partition unchanged (κ = ARI = 1.00) in the ant, zebrafish and mouse sessions and changed it in the rat (κ 0.97, ARI 0.94) and fly (κ 0.85, ARI 0.91). Changepoints are unaffected by this variant by construction (Jaccard 1.00).

Repeating the base run with seed 42 reproduced it exactly in all sessions. Across seeds 1 -10 the number of changepoints varied from 12 to 18 (ant), 10 to 14 (zebrafish), 25 to 51 (mouse), 26 to 42 (rat) and 47 to 58 (fly) (Table 8). The mean κ against the base was 0.58 (minimum -0.09) in the ant, 0.17 (0.15) in the zebrafish, 0.68 (0.10) in the mouse, 0.88 (0.60) in the rat and 0.88 (0.80) in the fly.

Mean pairwise κ among seeds was 0.50, 0.99, 0.51, 0.88 and 0.90, with minima of -0.09, 0.94, -0.04, 0.57 and 0.79. The zebrafish result is notable: the ten alternative seeds agreed closely with one another (pairwise κ 0.94-1.00) but all disagreed with the base by κ (≤0.17) while ARI stayed at 0.91 -0.99, indicating that the base seed (42) gave a partition distinct from that of the alternative seeds. Stability across seeds was highest in the rat and fly and lowest, by κ, in the zebrafish, ant and mouse; it was not explained by recording length or segment count alone (mouse: 37 segments, mean κ 0.68; rat: 34 segments, 0.88). No seed ensemble was run at *R* > 23.

**Table 8.** Sensitivity of segmentation and classification to permutation count, resolution architecture, feature scaling and seed, relative to the base run (*R* = 23, seed 42).

| **Session** | **Variant** | **Changepoints (n)** | **Matched to base (n)** | **Jaccard** | **Cohen's κ** | **ARI** |
|---|---|---|---|---|---|---|
| *Camponotus sp* | Base (R = 23, seed 42) | 12 | n/a | n/a | n/a | n/a |
| *Camponotus sp* | R = 99<sup>*</sup> | 18 | 11 | 0.58 | 0.72 | 0.58 |
| *Camponotus sp* | R = 199 | 18 | 11 | 0.58 | 0.72 | 0.58 |
| *Camponotus sp* | R = 499 | 18 | 11 | 0.58 | 0.72 | 0.58 |
| *Camponotus sp* | Unfused 5 Hz set | 16 | 8 | 0.40 | 0.52 | 0.49 |
| *Camponotus sp* | Unfused 10 Hz | 16 | 9 | 0.47 | -0.16 | 0.44 |
| *Camponotus sp* | z-scored GMM | 12 | 12 | 1.00 | 1.00 | 1.00 |
| *Camponotus sp* | Repeat, seed 42 | 12 | 12 | 1.00 | 1.00 | 1.00 |
| *Camponotus sp* | Seeds 1-10, median [range] | 15 [12-18] | 12 [11-12] | 0.75 [0.58-1.00] | 0.73 [-0.09-1.00] | 0.57 [0.43-1.00] |
| *D. rerio* | Base (R = 23, seed 42) | 8 | n/a | n/a | n/a | n/a |
| *D. rerio* | R = 91 | 14 | 8 | 0.57 | 0.17 | 0.91 |
| *D. rerio* | R = 199 | 15 | 8 | 0.53 | 0.17 | 0.90 |
| *D. rerio* | R = 499 | 15 | 8 | 0.53 | 0.17 | 0.90 |
| *D. rerio* | Unfused 5 Hz | 10 | 6 | 0.50 | 0.18 | 0.79 |
| *D. rerio* | Unfused 10 Hz | 5 | 5 | 0.62 | 0.95 | 0.93 |
| *D. rerio* | z-scored GMM | 8 | 8 | 1.00 | 1.00 | 1.00 |
| *D. rerio* | Repeat, seed 42 | 8 | 8 | 1.00 | 1.00 | 1.00 |
| *D. rerio* | Seeds 1-10, median [range] | 14 [10-14] | 8 [8-8] | 0.57 [0.57-0.80] | 0.17 [0.15-0.17] | 0.91 [0.91-0.99] |
| *M. musculus* | Base (R = 23, seed 42) | 36 | n/a | n/a | n/a | n/a |
| *M. musculus* | R = 91 | 56 | 33 | 0.56 | 0.40 | 0.29 |
| *M. musculus* | R = 199 | 57 | 32 | 0.52 | 0.40 | 0.29 |
| *M. musculus* | R = 499 | 63 | 31 | 0.46 | 0.36 | 0.17 |
| *M. musculus* | Unfused 5 Hz | 19 | 13 | 0.31 | 0.66 | 0.59 |
| *M. musculus* | Unfused 10 Hz | 47 | 30 | 0.57 | 0.44 | 0.35 |
| *M. musculus* | z-scored GMM | 36 | 36 | 1.00 | 1.00 | 1.00 |
| *M. musculus* | Repeat, seed 42 | 36 | 36 | 1.00 | 1.00 | 1.00 |
| *M. musculus* | Seeds 1-10, median [range] | 38.5 [25-51] | 34.5 [24-36] | 0.79 [0.64-1.00] | 0.66 [0.10-1.00] | 0.54 [0.31-1.00] |
| *R. norvegicus* | Base (R = 23, seed 42) | 33 | n/a | n/a | n/a | n/a |
| *R. norvegicus* | R = 91 | 38 | 31 | 0.78 | 0.90 | 0.86 |
| *R. norvegicus* | R = 199 | 48 | 28 | 0.53 | -0.27 | 0.71 |
| *R. norvegicus* | R = 499 | 49 | 28 | 0.52 | -0.25 | 0.72 |
| *R. norvegicus* | Unfused 5 Hz | 27 | 22 | 0.58 | 0.55 | 0.77 |
| *R. norvegicus* | Unfused 10 Hz | 41 | 32 | 0.76 | 0.79 | 0.78 |
| *R. norvegicus* | z-scored GMM | 33 | 33 | 1.00 | 0.97 | 0.94 |
| *R. norvegicus* | Repeat, seed 42 | 33 | 33 | 1.00 | 1.00 | 1.00 |
| *R. norvegicus* | Seeds 1-10, median [range] | 32 [26-42] | 31 [26-32] | 0.87 [0.67-0.94] | 0.93 [0.60-0.96] | 0.88 [0.77-0.95] |
| *D. melanogaster* | Base (R = 23, seed 42) | 50 | n/a | n/a | n/a | n/a |
| *D. melanogaster* | R = 91 | 60 | 49 | 0.80 | 0.80 | 0.86 |
| *D. melanogaster* | R = 199 | 59 | 49 | 0.82 | 0.81 | 0.87 |
| *D. melanogaster* | R = 499 | 60 | 49 | 0.80 | 0.80 | 0.86 |
| *D. melanogaster* | Unfused 5 Hz | 31 | 31 | 0.62 | 0.46 | 0.44 |
| *D. melanogaster* | Unfused 10 Hz | 49 | 46 | 0.87 | 0.83 | 0.89 |
| *D. melanogaster* | z-scored GMM | 50 | 50 | 1.00 | 0.85 | 0.91 |
| *D. melanogaster* | Repeat, seed 42 | 50 | 50 | 1.00 | 1.00 | 1.00 |
| *D. melanogaster* | Seeds 1-10, median [range] | 49.5 [47-58] | 49 [47-50] | 0.96 [0.83-1.00] | 0.84 [0.80-1.00] | 0.91 [0.86-1.00] |

Abbreviations: ARI, adjusted Rand index; GMM, Gaussian mixture model; *R*, permutation count. Matched, changepoints matched one-to-one to the base set within one coarse window (0.2 s); Jaccard, m/(n<sub>base</sub> + n<sub>variant</sub> - m); κ and ARI compare frame-wise F/T/L vectors (P5, before adjudication). Seed summaries across seeds 1-10 for κ against the base (mean; minimum) and pairwise κ among seeds (mean; minimum): ant 0.58; -0.09 and 0.50; -0.09; zebrafish 0.17; 0.15 and 0.99; 0.94; mouse 0.68; 0.10 and 0.51; -0.04; rat 0.88; 0.60 and 0.88; 0.57; fly 0.88; 0.80 and 0.90; 0.79. Unfused sets are the fine (10 Hz) and coarse (5 Hz) e.divisive candidate sets of the base run passed directly to P5. <sup>\*</sup> *R* = 99 and *R* = 91 are interchangeable for this purpose (Section 2.7.2); *R* = 99 was run in the ant session.

### 3.5. Feature ablation and reproducibility

Feature ablation and the reproducibility re-runs were performed for all five sessions (Table 9). Refitting the GMM without one feature at a time (Section 2.14.1) changed the partition to very different extents among sessions. In the ant and zebrafish, omitting mean velocity, displacement rate or the zero-velocity proportion left the partition unchanged (ARI = 1.00), whereas omitting log duration (ant, ARI 0.32) or the SD of log(1 + Ω) (zebrafish, ARI 0.18) altered it substantially. In the mouse, rat and fly every feature changed the partition (ARI 0.23-0.56, 0.41-0.77 and 0.33-0.79); four of five features in the mouse and three of five in the rat and fly fell below the descriptive 0.5 threshold. Log duration is itself a product of the segmentation stage, so the partition depends on the segmentation as well as on the kinematic features (inference from the feature definition). The ant and zebrafish tables contain only 13 and 9 segments, and an ablation on so few observations mostly reflects how little data constrain the mixture model.

Re-execution of P5 with the same seed and stored segment table reproduced the stored state vector exactly (0 frames differing) in all five sessions. Re-derivation of P7 from the stored adjudication decisions also gave 0 differing frames in all five. The re-runs took 0.23 -4.5 s, the longest for the fly session (19,999 frames). This shows repeatability under identical input, configuration and environment, not reproducibility across installations (Section 2.14.3).

**Table 9.** Feature ablation and reproducibility.

| **Analysis** | ***Camponotus* sp.** | ***D. rerio*** | ***M. musculus*** | ***R. norvegicus*** | ***D. melanogaster*** |
|---|---|---|---|---|---|
| Segments in the GMM fit (n) | 13 | 9 | 37 | 34 | 51 |
| ARI, mean velocity omitted | 1.00 | 1.00 | 0.26 | 0.41 | 0.52 |
| ARI, SD of log(1 + Ω) omitted | 0.64 | 0.18 | 0.39 | 0.77 | 0.79 |
| ARI, displacement rate omitted | 1.00 | 1.00 | 0.56 | 0.66 | 0.41 |
| ARI, log duration omitted | 0.32 | 0.59 | 0.36 | 0.50 | 0.43 |
| ARI, zero-velocity proportion omitted | 1.00 | 1.00 | 0.23 | 0.45 | 0.33 |
| P5 frames differing on re-run | 0 | 0 | 0 | 0 | 0 |
| P7 frames differing on re-run | 0 | 0 | 0 | 0 | 0 |
| Re-run time (s) | 0.24 | 0.23 | 0.64 | 0.59 | 4.53 |

Abbreviations: ARI, adjusted Rand index between the full-feature partition (G = 3) and the partition with one feature omitted; descriptive, non-validated thresholds: <0.5 large, 0.5-<0.8 moderate, ≥0.8 little influence (Section 2.14.1).

### 3.6. Comparison with a velocity-threshold baseline

A frame-wise velocity-percentile classifier (F if velocity ≤P10, L if ≥P60, T otherwise; Section 2.14.2) served as the existing-method reference point. Scored against the reference P7 vector, it agreed on 55.9% (ant), 56.9% (zebrafish), 26.3% (mouse), 58.6% (rat) and 37.0% (fly) of frames, against chance-expected agreement of 31.7, 29.4, 22.9, 44.8 and 28.8%; Cohen’s κ was 0.35, 0.39, 0.04, 0.25 and 0.12 (Table 10). The unadjudicated classifier output (P5), scored against the same reference, was left unchanged by adjudication in 77.9% (ant), 36.7% (zebrafish), 80.0% (mouse), 87.3% (rat) and 76.9% (fly) of frames. P5 therefore agreed with the reference more closely than the threshold labels in the ant, mouse, rat and fly sessions and less closely in the zebrafish session, where adjudication reassigned 152.9 s of F/L frames to T and the first 4.96 s from T to L (Section 3.1). The P5 figure is not independent of the reference, which was obtained by adjudicating the P5 output, whereas the threshold labels are independent of it (Section 2.14.2); the comparison describes how much correction each approach leaves to the adjudicator and is not an estimate of accuracy against an external truth.

The baseline thresholds were session-relative and varied widely. P10 was 0 cm·s^-1^ in every session, because more than 10% of frames had zero velocity, so F under the baseline equals the zero-velocity frames. P60 was 1.43, 5.51, 2.36 and 1.05 cm·s^-1^ in the ant, zebrafish, mouse and fly. In the rat P60 was also 0 (more than 58% zero-velocity frames), which leaves no frame for T: the baseline then reduced to two classes, F for zero velocity and L for any movement, whereas the reference contained all three. In the mouse, where the reference assigns 88% of frames to T, a baseline that confines T to the band between P10 and P60 agreed barely above chance (κ 0.04).

**Table 10.**
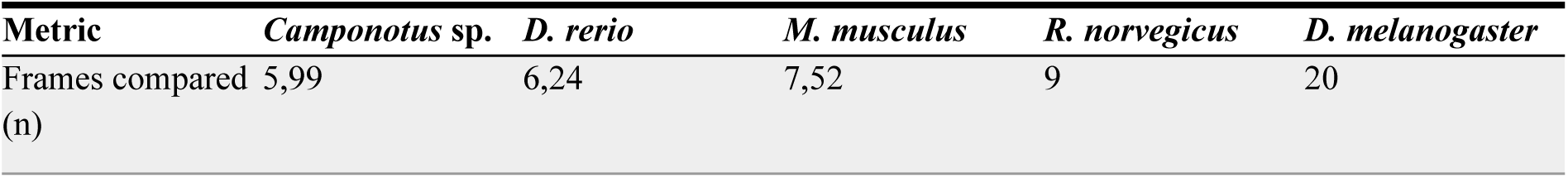
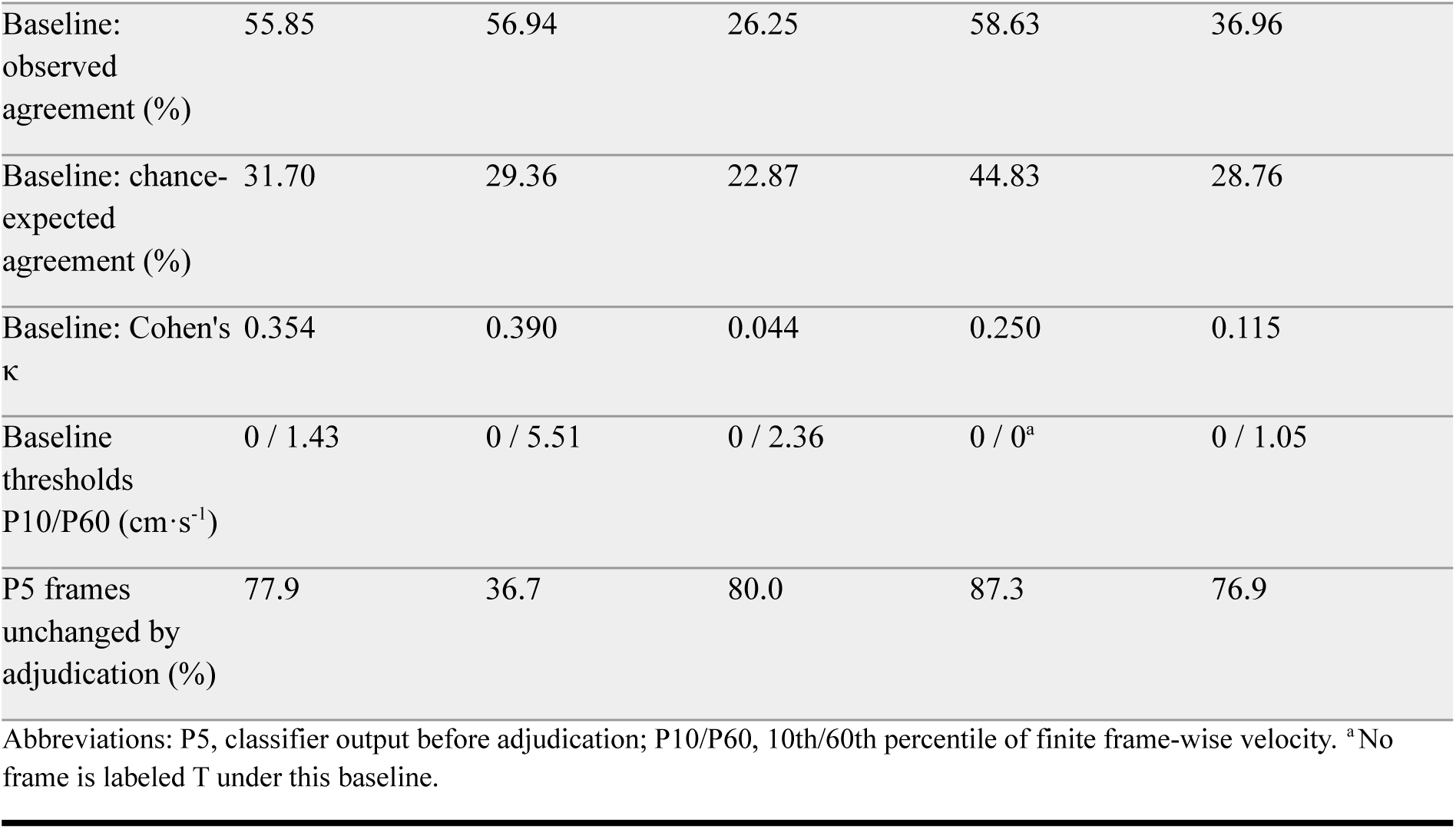
Agreement of a velocity-threshold baseline and of the unadjudicated classifier output with the reference (P7, rater D.S.).

| **Metric** | ***Camponotus* sp.** | ***D. rerio*** | ***M. musculus*** | ***R. norvegicus*** | ***D. melanogaster*** |
|---|---|---|---|---|---|
| Frames compared (n) | 5,99 | 6,24 | 7,52 | 9 | 20 |
| Baseline: observed agreement (%) | 55.85 | 56.94 | 26.25 | 58.63 | 36.96 |
| Baseline: chance-expected agreement (%) | 31.70 | 29.36 | 22.87 | 44.83 | 28.76 |
| Baseline: Cohen's κ | 0.354 | 0.390 | 0.044 | 0.250 | 0.115 |
| Baseline thresholds P10/P60 (cm·s<sup>-1</sup>) | 0 / 1.43 | 0 / 5.51 | 0 / 2.36 | 0 / 0<sup>a</sup> | 0 / 1.05 |
| P5 frames unchanged by adjudication (%) | 77.9 | 36.7 | 80.0 | 87.3 | 76.9 |

Abbreviations: P5, classifier output before adjudication; P10/P60, 10th/60th percentile of finite frame-wise velocity. <sup>a</sup> No frame is labeled T under this baseline.

### 3.7. Agreement with the reference adjudication

The decisions of raters O.M. and A.B. were scored against the reference P7 vector of rater D.S. (Section 2.15; Table 11). In all five sessions the reviewed domain covered the whole recording, so frame-wise agreement refers to the whole recording; no confidence intervals were computed. Rater O.M. reproduced the reference exactly in four sessions (frame accuracy 100%, κ 1.00) and in 98.0% of frames (κ 0.956) in the zebrafish. In the zebrafish all three raters excluded the 4.96 s T episode at the start of the session (episode 1) and set its reclassification target to L; O.M. additionally applied the eligible leading gap correction (frames 1-490, context F), which turned the 124 frames of the episode to F, whereas the other two left the gap unapplied. This was the only difference: O.M.’s final state differed from the reference for one of the four P5 T episodes of the zebrafish session and for none of the 3, 9, 12 and 19 episodes of the other sessions.

Rater A.B. reproduced the reference exactly in the ant, zebrafish and fly sessions. In the mouse A.B.’s accuracy was 91.9% (κ 0.46); the entire difference is one gap decision, the 24.5 s gap between episodes 1 and 2 (frames 561-1,172), which the reference corrected to F (context overrides F/F) and A.B. to T (overrides T/T). Because F occupies only 11.3% of the reference mouse session, this single decision lowered A.B.’s recall of F to 0.28. In the rat A.B.’s accuracy was 70.9% (κ 0.41; recall F 0.86, T 0.52, L 0.00; precision 0.76, 0.68, 0.00): A.B. applied eight gap corrections (six to F, two to T; 213.4 s), whereas the reference applied three, all to T (69.8 s), and A.B.’s L frames (3.6% of the session) did not overlap the reference L frames (1.2%). Episode retention decisions of A.B. matched the reference in all sessions. The disagreements are therefore located in gap decisions and context overrides and not in the retention of T episodes.

The three-rater descriptors give the same picture: Fleiss’ κ 1.00, 0.97, 0.68, 0.61 and 1.00 and Gwet’s AC1 1.00, 0.98, 0.94, 0.74 and 1.00 (ant, zebrafish, mouse, rat, fly), with unanimous labels on 100, 98.0, 91.9, 70.9 and 100% of frames. The differing decisions changed the session-level state composition: F occupied 58.6% (D.S., O.M.) versus 66.0% (A.B.) of the rat session and 11.3% versus 3.2% of the mouse session, and T 40.1% versus 30.4% and 88.0% versus 96.1% (Table 11). O.M.’s vector was identical to the reference in four of five sessions, and all raters were developers of the system, so identical vectors may reflect shared conventions as well as independent convergence; this cannot be separated from the outputs.

**Table 11.** Agreement of raters with the reference adjudication.

| **Metric** | ***Camponotus* sp.** | ***D. rerio*** | ***M. musculus*** | ***R. norvegicus*** | ***D. melanogaster*** |
|---|---|---|---|---|---|
| Frames (N) | 5,989 | 6,235 | 7,515 | 9,000 | 19,999 |
| O.M.: frame accuracy (%) / κ | 100 / 1.00 | 98.0 / 0.956 | 100 / 1.00 | 100 / 1.00 | 100 / 1.00 |
| A.B.: frame accuracy (%) / κ | 100 / 1.00 | 100 / 1.00 | 91.9 / 0.458 | 70.9 / 0.408 | 100 / 1.00 |
| A.B.: recall F / T / L | 1.00 / 1.00 / n/a | 1.00 / 1.00 / 1.00 | 0.28 / 1.00 / 1.00 | 0.86 / 0.52 / 0.00 | 1.00 / 1.00 / 1.00 |
| A.B.: precision F / T / L | 1.00 / 1.00 / n/a | 1.00 / 1.00 / 1.00 | 1.00 / 0.92 / 1.00 | 0.76 / 0.68 / 0.00 | 1.00 / 1.00 / 1.00 |
| O.M.: recall F / T / L | 1.00 / 1.00 / n/a | 1.00 / 1.00 / 0.00 | 1.00 / 1.00 / 0.00 | 1.00 / 1.00 / 0.00 | 1.00 / 1.00 / 0.00 |
| O.M.: precision F / T / L | 1.00 / 1.00 / n/a | 0.94 / 1.00 / n/a | 1.00 / 1.00 / 1.00 | 1.00 / 1.00 / 1.00 | 1.00 / 1.00 / 1.00 |
| P5 T episodes (N) | 3 | 4 | 9 | 12 | 19 |
| Episodes with the reference final state, O.M. / A.B. | 3/3 | 4/4 | 9/9 | 12/12 | 19/19 |
| Three raters: Fleiss' κ / Gwet's AC1 | 1.00 / 1.00 | 0.97 / 0.98 | 0.68 / 0.94 | 0.61 / 0.74 | 1.00 / 1.00 |
| Minimum pairwise κ | 1.00 | 0.956 | 0.458 | 0.408 | 1.00 |
| Unanimous frames (%) | 100 | 98.0 | 91.9 | 70.9 | 100 |
| State composition F / T / L (% of session), D.S. | 24.0 / 76.0 / 0 | 30.9 / 67.1 / 2.0 | 11.3 / 88.0 / 0.7 | 58.6 / 40.1 / 1.2 | 33.7 / 64.0 / 2.3 |
| O.M. | 24.0 / 76.0 / 0 | 32.9 / 67.1 / 0 | 11.3 / 88.0 / 0.7 | 58.6 / 40.1 / 1.2 | 33.7 / 64.0 / 2.3 |
| A.B. | 24.0 / 76.0 / 0 | 30.9 / 67.1 / 2.0 | 3.2 / 96.1 / 0.7 | 66.0 / 30.4 / 3.6 | 33.7 / 64.0 / 2.3 |

Abbreviations: AC1, Gwet's agreement coefficient; n/a, state absent in the reference or not predicted. Recall and precision treat the D.S. vector as truth. Episode-level agreement compares the modal label of each rater's vector within each P5 T episode. Confidence intervals were not computed (Section 2.15).

## 4. Discussion

SMKA converts single-animal centroid trajectories from five taxa, recorded at 25 and 60 fps in rectangular and circular arenas and in overhead and side view, into F/T/L state vectors, transition statistics and exploratory T-subclusters with one fixed parameter set (Tables 3, 5-7). All reported sessions passed coordinate screening, and re-execution with the stored seed reproduced the classifier and adjudicated outputs exactly in all five sessions (Table 9). The corpus therefore demonstrates the feasibility of the workflow on heterogeneous input.

The states are not given in advance: these are kinematic partitions that the classifier pre-assigns and the adjudicator confirms or corrects. Manual scoring cannot supply a reference before that step, because without a threshold-free criterion locomotion cannot be told apart from T by eye. Once exported, the adjudicated vector is the reference, and the decisions of other raters, of the unadjudicated classifier and of the baseline can be scored against it, as was done here (Sections 3.6 and 3.7). Two limits followed from this design. The reference was the judgment of one rater, and a state vector that other raters reproduce was shown to be reproducible and not shown to be biologically valid; the F, T and L labels remained operational, as stated in Section 1.

The changepoint set was the least stable element of the pipeline. Larger permutation counts added changepoints in every session while retaining most of the base set (Table 8), as expected if *R* = 23 acts as a conservative filter through the coarse resolution of its p-values (Section 3.4.1). The mouse did not plateau by *R* = 499, and across seeds 1-10 the number of changepoints spanned 4 (zebrafish) to 26 (mouse) within a session. Label-sensitive and label-invariant agreement separated in the zebrafish and rat (κ low, ARI high), which is compatible with small changes in the partition being amplified by the velocity-rank labeling of mixture components. In the zebrafish the base seed was itself the outlier among eleven seeds. Seed stability differed between sessions (mean κ against the base 0.17–0.88), and a determinant search was not performed.

Our findings frame the use of *R* = 23. Because the adjudicated vector and not the segmentation sets the final states, what the segmentation stage must supply is an adjudicable segment table at low computational load. *R* = 23 gave the shortest tables, with boundaries largely contained in those obtained at higher *R*, and no larger count gave a segmentation that was demonstrably more adjudicable or more stable across seeds (no seed ensemble was run at *R* > 23). *R* = 23 is a heuristic operating value, not a converged estimate, and *R* and seed should be reported with every analysis. A seed ensemble, a higher *R* (∼2,000) or a consensus across runs might reduce the variability, however this speculation remains future work.

No unfused candidate set reproduced the fused set, and in the fly the fused set was close to the 10 Hz set (Table 8). The fusion rule retains a boundary on the evidence of angular-velocity variance alone (Section 2.7.3), and between a third and almost two thirds of the pooled candidates were merged (Table 5). Whether fusion improves the segmentation relative to either resolution is not decided by agreement among variants, and should be considered as an objective for further investigation.

The mixture was fixed at three components, whereas the BIC favored two to five, and the L component was nearly empty (0-2.3% of any session), so the scheme worked mainly as F versus T (Section 3.2). The F episodes of the ant (one episode of 57.5 s), zebrafish and mouse are periods of near-zero displacement and cannot be called freezing without independent behavioral evidence to collect; the same applies to the rat, in which F occupied 58.6% of the session. The feature ablation indicates that the partition rests on different features in different sessions, and on only two of five features in the sessions with the fewest segments (Section 3.5).

Adjudication carried substantial weight. Between 12.7 and 63.3% of frames changed label between P5 and P7 (Table 5). Because only the first T segment of each confirmed episode keeps T at re-execution and gap-level correction can return the remainder to T (Section 2.10), the T share of P7 reflects the gap rules and the raters’ context overrides as well as the classifier, most visibly in the zebrafish. This is by design: the operator corrects classifier errors that no feature set can resolve, and every decision is recorded in the adjudication report. It also means the P7 vector is the joint product of classifier, operator and rules, so P7-based metrics should be reported together with the adjudication report and the fraction of frames relabeled.

Rater O.M. reproduced the reference in four sessions and in 98% of the zebrafish frames; rater A.B. reproduced it in three sessions and in 92% and 71% of the mouse and rat frames (Table 11). The disagreements were located in gap decisions and context overrides and not in the retention of T episodes: in the zebrafish a single leading-gap decision changed the final state of one 4.96 s episode, a single override changed the mouse F share from 11.3% to 3.2%, and the differing gap decisions in the rat shifted the session F and T shares by 7.4 and 9.7 percentage points. Differences of this size would matter for between-group comparisons of state durations. The adjudication report makes each such decision auditable, which is the intended property of the HIL stage, and the results indicate that gap and override rules are where a written adjudication protocol would help most. All raters were developers working without written instructions, and the reference is itself one rater’s adjudication, so the agreement estimates are not true independent-rater reliability.

The T-subtype partitions were not stable in the sessions with enough segments to test: bootstrap confidence was 0.45-0.58 and 5-44% of segments were stable in the mouse, rat and fly, the selected K was at the upper limit of the range in the mouse and fly, and single-segment clusters contributed to the silhouette (Section 3.3). The subtypes are an exploratory description of heterogeneity among T segments, as stated in Section 2.13, and not categories. Sp (0.75-0.97) was determined by 1-16 transitions and, when no T→L transition occurred, by the count alone (Section 3.2). Transition statistics, T-subtypes and Sp are therefore reported as exploratory descriptors; their behavioral interpretation is outside the scope of this methods study.

Scored against the reference, the velocity-percentile baseline agreed above chance but to a limited degree (κ 0.04-0.39), and the unadjudicated classifier output was left unchanged by adjudication in 36.7-87.3% of frames (Table 10). The two approaches define states differently: the baseline labels frames independently by session percentiles and cannot represent a transitional class when more than 60% of frames have zero velocity (rat), whereas SMKA classifies temporally segmented episodes on the joint distribution of five kinematic features and then adjudicates them. The classifier figure is not independent of the reference, so the comparison shows how much correction each approach leaves to the adjudicator and not accuracy against an external truth. Pose-based and unsupervised approaches (Wiltschko et al., 2015; Pereira et al., 2022; Weinreb et al., 2023; Lin, 2023) resolve finer behavioral structure from richer input, at the cost of training data and post hoc interpretation of discovered motifs; SMKA trades that resolution for a compact, centroid-only representation. Head-to-head comparison with these methods or with alternative changepoint detectors (Killick et al., 2011; Harchaoui et al., 2009; Truong et al., 2017) would assess superiority of either in future investigations.

The reference is a single rater’s adjudication, and all three raters were developers of the system who worked without written instructions. Each taxon was a single recording from a different source, the trajectories were extracted by one author with default tracker settings, and the zebrafish side view was treated as two-dimensional. *R* = 23 is a heuristic operating value with limited permutation-test resolution (minimum attainable p = 1/24). Transition statistics, T-subtypes and Sp are exploratory and were not evaluated against behavioral measures. The segment counts in the ant and zebrafish sessions were low.

The prospective work follows from these limitations: (i) a written adjudication protocol and adjudication by raters independent of the developers, with the reference defined by more than one rater; (ii) multi-subject, multi-group data to test whether F/T/L measures respond to treatment, and Sp and the T-subtypes against independent behavioral measures; (iii) seed ensembles, higher *R* and comparison with alternative changepoint detectors; and (iv) a subtyping procedure that uses all segments of an episode and a larger episode sample.

## 5. Conclusions

SMKA produced compact F/T/L state sequences, transition statistics and exploratory T-subclusters from centroid trajectories of five taxa under a single parameter set, and its classifier and adjudicated outputs were exactly repeatable. Two further raters reproduced a reference adjudication fully in most sessions and partly in two, with differences confined to gap decisions and context overrides. The outputs depended on the permutation count and seed and on the operator’s gap decisions, and the subtype and Sp analyses rest on few segments and transitions. The study demonstrates the feasibility of the method. Biological validity of the states, T-subtypes or Sp remains future development.

